# A Pre-clinical model of Bone Marrow Mesenchymal Stem Cell-Mediated Niche Defense against Platinum Toxicity in Hematopoietic Progenitors

**DOI:** 10.64898/2026.12.10.770433

**Authors:** Lekhika Pathak, Partha Jyoti Saikia, Bidisha Pal, Partheevjyoti Dutta, Upasha Sarmah, Nihar Ranjan Das, Reza B Mokhtari, Rika Tsuchida, Herman Yeger, Bikul Das

**Affiliations:** Department of Cancer and Stem Cell Biology, KaviKrishna Laboratory (Autonomous), Research Park, Indian Institute of Technology Guwahati, Guwahati, Assam, India; KaviKrishna Telemedicine Care, Sualkuchi, Guwahati, Assam, India; Department of Environmental Carcinogenesis and Food Safety, KaviKrishna Laboratory (Autonomous), Research Park, Indian Institute of Technology Guwahati, Guwahati, Assam, India; Department of Experimental Therapeutics, Thoreau Laboratory for Global Health, M2D2University of Massachusetts, Lowell, MA, USA; Department of Environmental Health and Stem Cell Toxicology, Thoreau Laboratory for Global Health, M2D2, University of Massachusetts, Lowell, MA, USA; Division of Pediatric Laboratory Medicine, The Hospital for Sick Children, Toronto, Ontario, Canada

**Keywords:** Stem cell altruism, Stem Cell Niche Defense, Squalene, Glutathione, p53–MDM2, MYC, Aryl hydrocarbon receptor, Environmental toxicants, Cisplatin, Viable but non culturable bacteria (VBNC), Bone Marrow Derived Stem Cells

## Abstract

Stem cell altruism is a stress-induced state in which a subset of stem cells transiently enhances its own survival, protects neighboring cells, and then relinquishes that state. Testing this in bone marrow requires an assay that links protection of neighbors to the stress response and to the eventual fate of the protective population. Building on our 2003 methylcellulose model of cisplatin-induced marrow injury and selective squalene-mediated cytoprotection, we developed a two-compartment, non-contact niche-defense assay separating CD271⁺/ABCG2⁺ bone marrow mesenchymal stem cells (BM-MSCs) from CD34⁺ hematopoietic stem and progenitor cells across a 0.4 µm membrane under serum-free hypoxia.

Purified adherent BM-MSCs survived cisplatin but neither retained naïve characteristics nor produced cytoprotective conditioned medium; a defined mesenchymal–hematopoietic suspension culture restored both. Over four weeks of cisplatin exposure, CFU-GEMM colonies fell approximately 65% without MSC support versus 24% with upper-compartment BM-MSCs. Protective BM-MSCs and surviving CD34⁺ cells shared a transient low-p53 state with reduced Ser15 phosphorylation, and MSCs showed transient expansion with increased extracellular glutathione, squalene and selected growth factors, followed within two weeks by apoptosis- and senescence-associated changes — a measurable cost to the protective population. Conditioned medium from these cells reduced oxidative damage and caspase-3 activity in recipient hematopoietic cells and supported MYC-dependent clonogenicity, with squalene recovered from MYC-associated chromatin. The platform further resolved niche defense during environmental toxicant–cisplatin co-exposure and mycobacterial and fusobacterial challenge, and supported characterization of clinical-grade MSC preparations.

Chemically and biologically distinct insults therefore converge on a single self-limiting, thiol- and isoprenoid-based stromal defense program.

## Introduction

Stem cell altruism describes a stress-induced adaptive response in which a subset of stem cells acquires enhanced survival and cytoprotective activity that benefits neighboring cells. Our previous studies identified a transient state characterized by enhanced stemness, antioxidant secretion and altered p53-MDM2 dynamics, providing an experimental basis for investigating this response (1) (2). We have recently formalized this as Adaptive Altruism: a physiological stem cell niche defense program in which stress-adapted cells transiently adopt a reversible low-p53 state, secrete cytoprotective factors, and then relinquish that state through apoptosis or differentiation; a program aggressive tumors are proposed to co-opt (3). The present assay was developed to examine this program in its physiological, non-malignant setting.

In bone marrow, reciprocal interactions between MSCs and HSCs provide a setting in which altruistic responses may contribute to niche defense against chemotherapy, environmental toxicants and pathogen-associated stress. Investigating these responses requires assays that link protection of neighboring cells with the molecular and secretory responses and subsequent fate of the protective populations. Here, we describe the experimental evolution of a bone marrow stem cell niche defense assay developed to address these requirements.

The selection of cisplatin as the initial injury model arose from our clinical experience and longstanding investigation of squalene-mediated cytoprotection. Since 1994, our rural oncology program has provided platinum-based chemotherapy to patients with head and neck squamous cell carcinoma and other malignancies. Managing treatment-associated bone marrow toxicity motivated us to develop a preclinical model of cisplatin-induced hematopoietic injury and investigate selective protection of normal progenitors. The conceptual basis for squalene-mediated cytoprotection and stem cell niche defense was subsequently outlined in *The Science Behind Squalene* (4), followed by our human BM-MNC model of cisplatin toxicity and selective cytoprotection (5).

This program established a human BM-MNC methylcellulose model of cisplatin-induced toxicity and selective squalene-mediated protection in 2003, followed by in vivo studies of protection against cisplatin and carboplatin toxicity in 2008 (5) (6). These findings prompted investigation of whether BM-derived cells could themselves generate a transferable protective response. The present study traces the evolution of that toxicity model into a stem cell niche defense assay for investigating stem cell altruism. Cisplatin provides a defined injury against which MSC survival, adaptive responses and support of hematopoietic recovery can be assessed. In the non-contact Boyden configuration, stromal and hematopoietic compartments undergo a shared cisplatin challenge, followed by washout and assessment of hematopoietic recovery with or without continued MSC support. Physical separation permits independent characterization of responding MSCs and recipient HSCs, linking functional protection with secretory changes, including extracellular squalene, and the subsequent fate of the protective population.

Conventional adherent culture can alter MSC phenotype, creating a need for complementary systems that preserve niche-associated characteristics while permitting functional assessment. Primary human BM-MSCs and HSCs reside within a specialized perivascular and endosteal niche governed by physiological hypoxia (1%–4% O₂) (7, 8). In native uncultured marrow, the most primitive mesenchymal progenitors express high levels of the low-affinity nerve growth factor receptor (CD271) and Prominin-1 (CD133). However, classical culture paradigms rely on plastic adherence in the presence of 10%–20% fetal bovine serum (FBS) under atmospheric normoxia (∼21% O₂). Under these non-physiological conditions, primary stromal cells undergo an adherence-associated phenotypic switch: CD271 and CD133 are rapidly lost, cell-matrix adhesion integrins such as CD49e are sharply upregulated, and stemness features degrade (9, 10).

Concurrently, HSCs cultured in isolation undergo progressive replicative exhaustion and myeloid lineage commitment, resulting in the rapid loss of multilineage colony-forming units (CFU-GEMM) and upstream long-term culture-initiating cells (LTC-ICs). While co-culture with mature MSCs can support immature hematopoietic progenitors (11, 12) conventional adherent stromal monolayers present culture-adapted phenotypes that fail to model native perivascular crosstalk. Moreover, standard static colony-forming assays such as those evaluating persistent chemotherapy toxicity in single-compartment methylcellulose (5) preclude dynamic secretome sampling and obscure the distinct contributions of stromal versus hematopoietic compartments. In that earlier study, exogenous supplementation with the lipophilic isoprenoid squalene protected hematopoietic progenitors from cisplatin-induced apoptosis and suppressed the formation of lipid-laden foam macrophages, yet the endogenous niche mechanisms driving such cytoprotection remained undefined.

To preserve primitive stroma ex vivo, we (13, 14) formulated a stemness-based framework positing that naïve MSCs exhibit extrinsic (niche-dependent) stemness requiring reciprocal signaling with primitive hematopoietic cells (10, 13, 14). Building on the phenotypic model initially characterized by (13), this study evaluates the functional and phenotypic performance of this serum-free, cell culture suspension system, establishes its quantitative LTC-IC and multilineage progenitor retention, and demonstrates its adaptation into a two-compartment Boyden chamber assay to resolve stem cell niche-defense mechanisms against genotoxic stress and the central cytoprotective role of squalene signaling. Thus, the goal of the Boyden chamber assay is to separate the two-stem cell compartment to study the MSC mediated niche defense against toxic agents.

There is another important rationale for developing this in vitro stem cell niche defense assay. While chemotherapy-induced marrow damage is traditionally viewed as a passive trigger for systemic immunosuppression and opportunistic sepsis, our collective findings reveal that microbial crosstalk within stem cell niches is governed by active cellular defense circuits. Building on our conceptual framework of squalene-mediated cytoprotection and hypoxia-driven niche biology (4–6), our laboratory has shown that primitive CD271^+^ BM-MSCs provide an immune-privileged hypoxic niche for dormant intracellular pathogens like *Mycobacterium tuberculosis* (7, 13). In our lung injury model, viral pneumonitis (MHV-1) activates CD271^+^ MSC altruism to rescue alveolar epithelial cells, yet dormant *Mtb* harbored inside these MSCs hijacks this proliferative surge to multiply intracellularly before escaping during delayed altruistic apoptosis to cause disease reactivation (2). Conversely, in malignant niches, mycobacteria-infected CSCs execute pyroptosis, releasing an extracellular HMGB1/p53 complex that triggers TLR2/4-dependent, self-amplifying bystander apoptosis to purge hypoxic stem cell reservoirs (15). Most recently, we demonstrated that oral dysbiotic microbiota (*Fusobacterium nucleatum*, *Porphyromonas gingivalis*) synergize directly with cisplatin via TLR4 signaling to accelerate this adaptive HIF-2*α*/ABCG2^+^ tumor stemness defense (TSD) reprogramming; an aggressive phenotype of CSCs and drive therapy resistance (16). Furthermore, our oral cancer models establish that microbial pathogens (*F. nucleatum*) and their lipopolysaccharides (LPS) cooperate with cisplatin to trigger TLR4-dependent stemness, producing a secretome that actively recruits naive BM-MSCs into an altruistic, cytoprotective phenotype (17, 18). These findings prompt the critical question of whether chemotherapy-injured BM-MSCs similarly engage this defense to govern pathogen susceptibility, sepsis, and dormancy. Therefore, we propose that an in vitro stem cell niche defense assay may be able to further develop this field of work.

A further rationale concerns chemical rather than microbial exposure, and here our interest predates the present assay. In “*The Science Behind Squalene*”, we considered adipose tissue as a reservoir for persistent organic pollutants and proposed a role for dietary and endogenous squalene in their handling (4). That question has remained active in our clinical practice in Assam, where dietary and water-borne exposures including arsenic, legacy organochlorines and food contaminants are a recurring concern among patients treated through our rural oncology program. It was shaped further by graduate training in clinical pharmacology and toxicology under Dr. Gideon Koren at the Hospital for Sick Children, Toronto, whose laboratory provided many of the compounds used in the toxicant experiments reported here. We have reviewed the environmental-health origins and broader translational context of this research program (19), and institutional context of linking environmental concerns in Assam separately (20).

We have reviewed this body of work and its translational context separately (18). These considerations motivated extending the assay beyond chemotherapy to environmental toxicants, allowing protective responses and microbial persistence to be examined within a common experimental framework. We also extended the work to study the aryl hydrocarbon receptor role in cancer progression (21).

The platform also has translational relevance. Selected functional findings were incorporated into our accompanying study of clinical-grade MSC preparations, which used Boyden co-culture to assess niche-defense related cytoprotection within a cGMP-aligned characterization framework (22). Here, we describe the assay’s experimental evolution from the 2003 BM-MNC toxicity model (5) and present additional functional, secretory and temporal characterization. Our objective is to establish a platform for investigating bone marrow stem cell altruism by connecting protection of hematopoietic progenitors with the responses and subsequent fate of supporting populations.

## Materials and Methods

### BM-MSC Isolation and Two-Phase Culture

Bone marrow aspirates from healthy adult donors (n=12) were collected with informed consent under institutional review board approval (Hospital for Sick Children, Toronto, and KaviKrishna Laboratory, Guwahati, Assam, India). BMMNCs were separated by Ficoll-Paque density gradient centrifugation as previously described (5).

### Phase 1 (Pre-culture)

Unfractionated BMMNCs were cultured for 7 days in non-adherent suspension flasks at 37 °C under 1% O₂ and 5% CO₂ in a serum-free medium adapted from Baksh et al. (9, 10): IMDM supplemented with 1% BSA, 5 µg/mL human insulin, 100 µg/mL human transferrin, 10 µg/mL low-density lipoprotein (LDL), 10⁻⁴ M 2-mercaptoethanol, and 0.01% Intralipid as a supplemental lipid source. Exogenous hematopoietic cytokines were omitted to prevent selective blast expansion and early differentiation priming. Suspension cells were harvested and fractionated by immunomagnetic selection using CD133 antibody, using the EasySep method (7). CD133+ cells are expanded in spheroid culture, and spheroids were subjected to immunomagnetic separation to obtain the CD133+/CD271⁺ cells. A defined input population comprising 60% CD133⁺/CD271⁺ and 40% CD133⁺/CD271⁻ cells were reconstituted to establish reciprocal stromal-hematopoietic co-culture.

### Phase 2 (Maintenance Culture)

Reconstituted cells were cultured in suspension for an additional 14 days in the identical lipid-supplemented serum-free base, supplemented with stem cell factor (SCF), thrombopoietin (TPO), and Flt3-ligand (Flt3-L) (13). IL-3 was omitted to avoid osteogenic progenitor commitment (9), and G-CSF and IL-6 were excluded to enforce quiescence rather than rapid blast expansion (14). A parallel control arm received identical base medium and cytokines supplemented with 20% FBS under standard conditions. In this non-adherent suspension system, MSCs and HSCs co-aggregate into micro-spheroids. In one experiment, 1 mg/mL polyvinyl alcohol (PVA) was substituted for BSA in the serum-free naïve MSC medium; repeating the phenotypic and functional analyses of Table 1 under these conditions have improved retention of LTC-IC and CFU-F activity relative to BSA.

**Table 1.** Serum free culture system maintains the primary MSC phenotype of CD271+/CD133 BMSCs*.

| **MSC phenotype assessment** | **CD271+/CD133+<br>serum free** | **CD271+/CD133+<br>20% FBS** |
|---|---|---|
| CD271 | 92.7 ± 3.6 | 11 ± 4.3 |
| CD133 | 73 ± 8.5 | 8 ±2.1 |
| CD45 | 24 ± 9.7 | 9.3 ± 2.1 |
| CD105 | 47.7 ± 12.2 | 84.4 ± 21.8 |
| CD73 | 56.3 ± 8.7 | 75 ± 14.4 |
| CD90 | 21 ± 6.5 | 73.5 ± 15.2 |
| VEGFR2 | 2 ± 1.2 | 1.2 ± 0.4 |
| ABCG2 | 24 ± 19.6 | 1.1 ± 0.4 |
| HIF-2α | 20± 17.2 | 2.1 ± 1.4 |
| Oct-4 | - | - |
| CFU-F/10<sup>6</sup> cells) | 4349 ± 1936 | 3910 ±1993 |

(\*) CD271+/CD133+ cells were cultured for two weeks with or without serum plus TPO, Flt3 ligand and SCF and subjected to flow cytometry. Note that about 92% of cells remained positive for CD271 in the serum-free culture system whereas only 11% cells remain CD271+ when grown in the presence of serum (details given in method). Oct-4 values were obtained by QPCR. n=5

### Mixed BM-MNC–neuroblastoma co-culture and phospho-p53 analysis

SH-SY5Y neuroblastoma colonies were generated separately in methylcellulose as described previously (5). Phase 1 BM-MNCs were maintained for 48 h in serum-free naïve MSC medium supplemented with 5% platelet lysate and growth factors, containing 0.25% methylcellulose to maintain discrete neuroblastoma colonies, before addition of 20 SH-SY5Y colonies. Co-cultures were exposed to 2 µM cisplatin with or without 25 µM squalene [Sigma, and dissolved in ethanol] for one week, after which neuroblastoma colonies were removed under microscopic guidance. For phospho-p53 analysis, recovered cells were depleted of lineage-positive cells using a human lineage cell depletion cocktail (STEMCELL Technologies, Vancouver, Canada) and separated into Lin⁻/CD133⁺ and Lin⁻/CD133⁻ fractions by immunomagnetic selection with CD133 MicroBeads (Miltenyi Biotec, Bergisch Gladbach, Germany). CD133 was selected because it is rarely expressed by SH-SY5Y cells, allowing residual migrated tumor cells to be excluded. Sorted fractions were fixed in [4% paraformaldehyde], permeabilised in [0.1% Triton X-100 or methanol], and stained with a phospho-p53 (Ser15) rabbit monoclonal antibody (Cell Signaling Technology, #82530) followed by a FITC-conjugated mouse anti-rabbit IgG secondary antibody (Santa Cruz Biotechnology, Santa Cruz, CA, USA). Events were acquired on [BD FACScan] with unstained and isotype controls, and the M2 region was set to define phospho-p53-positive events.

### Immunophenotyping and Progenitor Clonogenic Assays

Cultured cells were evaluated by flow cytometry using singlet gating and fluorescence-minus-one (FMO) controls for CD271, CD133, CD45, CD105, CD73, CD90, VEGFR2, ABCG2, and intracellular HIF-2α. Expression of *Oct-4* was evaluated by quantitative real-time PCR (qPCR). To quantify stromal progenitor frequency, CD271⁺/CD45⁻ cells constituting 34% of the Phase 2 harvest were immunomagnetically isolated and plated in standard CFU-F assays, expressed per 10⁶ input cells. Hematopoietic colony-forming capacity was determined by plating unsorted cells harvested after Phase 2 in complete methylcellulose medium containing rhEPO, rhSCF, rhGM-CSF, and rhIL-3 at a density of 1×10^4 cells per plate in 35 mm culture dishes. CFU-GEMM and CFU-GM colonies were scored at day 14 using established morphological criteria (5). Trilineage differentiation of sorted CD271⁺/CD45⁻ cells were assessed as described (13).

### Limiting Dilution LTC-IC Assays

To assess primitive HSC potential, CD34⁺ cells were immunomagnetically sorted from Phase 2 suspension cultures. Cells were seeded in limiting dilution onto pre-established irradiated stromal feeder layers in myelocult medium supplemented with hydrocortisone. Co-cultures were maintained for 5 to 6 weeks at 37 °C and 5% CO₂ with weekly half-medium changes. At week 5-6, individual wells were harvested, overlaid in complete methylcellulose medium, and incubated for an additional 14 days to detect secondary colony formation (CFU-GEMM, CFU-GM, BFU-E). Wells demonstrating secondary colonies were scored as positive, and LTC-IC frequencies were calculated using Poisson statistics.

### Culture of pure CD271+/CD45- cells in vitro in serum-free medium

The Naïve MSC media without Flt-3 ligand, but 5% human platelet lysate was used to culture the human CD271+/CD45- cells. **Platelet lysate preparation:** Platelet-rich plasma was isolated from anticoagulated whole blood by low-speed centrifugation at approximately 200 × g for 10 min. The platelet-containing plasma layer was collected and subjected to two to three freeze–thaw cycles, with freezing at −80°C followed by complete thawing in a 37°C water bath. A 10% CaCl₂ solution was added at 20 µL per 1 mL of plasma to induce clot formation. The preparation was subsequently centrifuged at 3,200-4,000 × g for 20 min to remove the clot, cellular debris and insoluble material. Only the supernatant was collected and passed through a sterile 0.22 µm filter. The recovered platelet lysate stock was supplemented with heparin at 2 IU/mL, aliquoted and stored at or below −20°C until use. Platelet lysate was added to naïve MSC adherent expansion medium at 5% (v/v), contributing 0.1 IU/mL heparin. Fresh heparin was added at a further 0.1 IU/mL, yielding a total final culture-medium heparin concentration of 0.2 IU/mL.

### Two-Stage Non-Contact Boyden Chamber Niche-Defense Assay

To model stromal niche-mediated cytoprotection without direct cell-cell contact, a two-stage Boyden chamber assay was adapted from our previous platinum toxicity studies (5). **Stage 1 (Acute Platinum Challenge):** Upper inserts (12 mm Transwell, 0.4 µm porous membrane) were coated with poly (2-hydroxyethyl methacrylate) (poly-HEMA) to inhibit attachment and maintain stroma as non-adherent spheroids. To provide spatial stability without restricting local cellular self-assembly, the upper-insert medium was prepared by adding 1% methylcellulose stock at 0.5 mL per 2.0 mL of final medium, giving a working concentration of 0.25% (w/v) and a viscosity of approximately 3– 10 cP. This low-viscosity matrix limited dynamic cell movement and allowed CD271⁺ MSCs to self-aggregate into compact spheroids without forming large necrotic clumps. Approximately 10,000 CD133+/CD271+ MSCs were pre-cultured in the upper insert for 3-4 days in 0.5 mL liquid serum-free medium. Purified human BM-derived Lin-/CD34⁺/CD38⁻/CD90+ HSCs (5,000 cells) were seeded into the lower chamber in 1.0 mL liquid medium. Both compartments were challenged simultaneously with 4 µM freshly prepared cisplatin (Cytoplatin 10 mg/ml, prepared in DMEM to make the 1 mM stock solution) for 72 h at 37°C under serum-free conditions. Control arms included uninjured HSCs and HSCs challenged with cisplatin without MSC support. The 4 µM cisplatin is chosen, as it shows LD50 toxicity to HSC progenitors. The same dose has no toxic effect on MSC compartment. A dose-response curve shows that 20 µM cisplatin/72 hours is required to exert 20-40% loss of viability to human MSCs grown in serum-rich media (data not shown). **Stage 2 (Platinum-Free Recovery Phase):** After 72 h, cisplatin-containing medium was thoroughly removed. MSCs were recovered, washed twice to eliminate residual platinum, and transferred to fresh poly-HEMA-coated inserts with 0.5 mL cisplatin-free medium. Cisplatin-treated HSCs were washed and transferred into the lower compartment containing 1.5 mL MethoCult M3134 supplemented with hematopoietic cytokines. Cells were co-cultured across the 0.4 µm membrane in the absence of cisplatin for an additional 14 days. Hematopoietic colonies (CFU-GM, BFU-E, CFU-GEMM) and foam-cell formation were scored in the lower layer at day 14. To provide spatial stability without restricting local cellular self-assembly, the medium in [upper insert / lower chamber / both] was prepared with 1% methylcellulose at 0.5 mL per 2.0 mL total volume, giving a final concentration of 0.25% (w/v) and a viscosity of approximately 3–10 cP. This low-viscosity matrix limited dynamic cell movement and allowed CD271⁺ MSCs to self-aggregate into compact spheroids without forming large necrotic clumps.

### Assays for ASC characterization

BM-MSCs were maintained in serum-free medium for 21 days. Cells were harvested on days 7 and 21 for quantitative PCR analysis of ASC-associated gene expression. Floating cells collected during days 19–21 were subjected to apoptosis assays. Adherent cells were evaluated for senescence-associated changes using bromodeoxyuridine (BrdU) incorporation, senescence-associated β-galactosidase activity and p21 expression. CM from day-7 and day-21 cultures was collected for measurement of cytokines and growth factors and for functional assessment of stem cell niche defense. Briefly, cisplatin-treated HSCs received conditioned medium from the respective BM-MSC cultures and were subsequently evaluated using a methylcellulose CFU assay. Cytoprotective activity was assessed by comparing colony formation with that of matched cisplatin-treated controls without BM-MSC-CM.

### qPCR Analysis for ASC Reprogramming

Total RNA was extracted from harvested upper-compartment CD271⁺ MSC spheroids before and after cisplatin exposure. The qPCR was performed to evaluate the expression of ASC markers following previously described approaches (2), downstream squalene-synthesis and antioxidant defense networks. Floating cells collected between days 19 and 21 were analyzed separately for expression of BAX, CDKN1A/p21, BBC3/PUMA, MDM2 and TP53/p53. The floating fraction was not combined with the remaining adherent cells for these analyses. Gene expression was measured using TaqMan gene-expression assays following our previously described approach (23). Human assays included MYC (Hs00153408_m1), EPAS1/HIF2A (Hs01026149_m1), HIF1A (Hs00153153_m1), NANOG (Hs02387400_g1), POU5F1/OCT4 (Hs03005111_g1), SOX2 (Hs00602736_s1), ABCG2 (Hs00184979_m1), CD44 (Hs01075862_m1), TP53 (Hs01034249_m1), MDM2 (Hs01066930_m1), BBC3/PUMA (Hs00248075_m1), CDKN1A/p21 (Hs00355782_m1) and BAX (Hs00180269_m1). Transcript levels were normalized to GAPDH (Hs00266705_g1), and relative expression was calculated using the comparative ΔΔCt method against the control group specified for each experiment.

### In-Cell Western for p53 and MDM2 Dynamics

Post-cisplatin MSC spheroids were gently dissociated, seeded into optical 96-well microplates, fixed with 4% paraformaldehyde, and permeabilized with 0.1% Triton X-100. Cells were stained with primary antibodies against p53 (DO-1) and MDM2, followed by IRDye 800CW and IRDye 680RD secondary antibodies. Signal intensities and temporal oscillation kinetics were acquired and quantified on a near-infrared fluorescence imaging system, normalized to CellTag 700 whole-cell stain as previously described (1).

### Conditioned-medium collection and secretome analysis

For day-7 secretome analysis, MSCs were cultured at 1 × 10⁵ cells/mL for 24 h in serum-free naïve MSC medium containing BSA, insulin, transferrin and Intralipid, without added SCF, TPO or platelet lysate. Untreated MSC controls underwent the same collection procedure. CM was collected for extracellular GSH and squalene measurements using previously described methods (6). GSH in MSC-CM was quantified using the Oxford Biomedical Research chemical colorimetric GSH assay. Samples were deproteinized with metaphosphoric acid and reacted with the methylsulfate reagent to form a GSH-thioether, which was converted under alkaline conditions to a chromophoric thione measured at 400 nm. GSH concentrations were determined against known GSH standards, corrected for sample dilution or concentration, and normalized to 1 × 10⁶ cells/mL. The normalized control extracellular GSH concentration was 1.2 µg/mL. Extracellular squalene in cell-CM and transcription factor-associated squalene from chromatin immunoprecipitates were quantified by adapting our validated reversed-phase HPLC-UV method originally developed for tissue and plasma pharmacokinetics (6). Following organic phase extraction (hexane for conditioned supernatants; MTBE/methanol for ChIP eluates), dried extracts were reconstituted in methanol and resolved on a 15-cm reversed-phase C_8_ analytical column (5µm particle size; Shimadzu HPLC system) under isocratic elution with 100% methanol. Squalene eluted cleanly at 5.1–5.2 min, identical to analytical standards (>99.3% purity), confirming the specificity of the chromatographic peak across both secretome and chromatin preparations. The cell culture CM was collected over 24 h from cultures seeded at 1 × 10^5^ cells/mL, with untreated controls maintained under identical collection conditions. Samples were mixed with propanol and hexane and vortexed to extract squalene into the organic phase. The clear upper hexane layer was transferred to a glass tube and evaporated under a nitrogen stream. The dried residue was reconstituted in 100 µL methanol and analyzed using a Shimadzu HPLC system with UV detection. Separation was performed on a 15-cm reversed-phase C8 analytical column containing 5-µm particles, using methanol as the mobile phase; squalene eluted within approximately 6 min. Quantification used known squalene standards. Concentrations were corrected for extraction and reconstitution volumes, normalized to a basis of 1 × 10⁶ cells/mL, and expressed relative to untreated MSC controls. Cytokines and growth factors were quantified by ELISA according to the manufacturers’ instructions. Results were expressed relative to CM from untreated MSC controls collected under corresponding conditions.

### Lipid extraction from MYC-associated chromatin preparations

Chip assay for MYC was performed as previously described (24). A modified Matyash method was selected because methanol–methyl tert-butyl ether (MTBE) based extraction partitions lipids into an accessible upper organic phase, facilitating collection while limiting carryover of the lower aqueous phase and insoluble material (25). Two parallel ChIP preparations, each containing 5 × 10^6^ cells, were processed as described above. Following anti-MYC immunoprecipitation, bead washing and elution, the eluates were pooled to obtain approximately 500 µL. DNA-column purification was omitted before lipid extraction. Lipids were extracted using a modified MTBE-water procedure based on the Matyash method. Following mixing and phase separation by centrifugation, the upper organic phase was collected, evaporated under nitrogen and reconstituted in HPLC mobile phase. Matched IgG preparations underwent equivalent processing, pooling and extraction.

### Caspase-3 activity assay

Apoptosis-associated caspase-3 activity was measured separately in floating cells collected between days 19 and 21 and in the remaining adherent MSCs harvested at day 21, following the manufacturer’s instructions and our previously described approach (23). Each cell fraction was collected separately, washed with phosphate-buffered saline and lysed using the assay lysis buffer. Following clarification by centrifugation, aliquots of the lysates were incubated with reaction buffer containing the chromogenic substrate DEVD-pNA for the duration specified by the manufacturer (Abcam #ab39401). Cell numbers were normalized to 1× 10^6 cells to report enzyme activity. Substrate cleavage was determined by measuring the absorbance of released p-nitroaniline at 405 nm. Following subtraction of assay background, caspase-3 activity was expressed as fold change relative to untreated MSC controls maintained under the same culture conditions. Floating and adherent populations were analyzed separately throughout.

### BrdU incorporation assay

DNA synthesis in the remaining adherent MSCs was assessed at day 21 using the BrdU Cell Proliferation ELISA Kit (Abcam, ab126556), following the manufacturer’s instructions and our previously described approach (23). Cisplatin-exposed MSCs and untreated controls maintained under the same culture conditions were incubated with BrdU during the final 24 hours before analysis. Incorporated BrdU was detected by colorimetric ELISA, and results were expressed as fold change relative to untreated MSC controls assessed at the same time point.

### Senescence-associated β-galactosidase assay

Senescence-associated β-galactosidase activity was measured in the remaining adherent MSCs at day 21 using C₁₂FDG (Thermo Fisher Scientific, D2893), as previously described (23). Cells were incubated with 100 nM bafilomycin A1 (Sigma, B1793) in growth medium at 37°C for 1 hour, followed by incubation with 33 µM C₁₂FDG for a further hour. Cells were then washed with PBS, and substrate-derived fluorescence was measured immediately using a fluorescence microplate reader. Results were expressed as fold change in relative fluorescence units compared with untreated MSC controls processed under identical conditions. BrdU incorporation and C₁₂FDG fluorescence were measured in parallel cultures.

### Flow-cytometric isolation of CD34⁺/ABCG2⁺ HSCs

Cells recovered from the lower-compartment cultures were stained with FITC-conjugated anti-human CD34 antibody (BioLegend, #343604) and PE-conjugated anti-ABCG2 antibody (Abcam, #ab3380). The ABCG2 antibody was conjugated using a SiteClick antibody-labeling kit, following our previously described approach (23). The CD34⁺/ABCG2⁺ population was isolated by fluorescence-activated cell sorting and used for subsequent culture and functional or molecular analyses. Separate aliquots were prepared for intracellular phospho-p53 analysis.

### MYC silencing by siRNA

MYC expression was silenced using Accell SMARTpool siRNA targeting human MYC (E-003282-00-0005; Dharmacon), following our previously described approach (23). CD34⁺/ABCG2⁺ HSCs were cultured in 24-well plates and treated with siRNA at a final concentration of 1 µM in Accell siRNA delivery medium. Parallel cultures received non-targeting siRNA (D-001910-01-20) under corresponding conditions. MYC knockdown was assessed by qPCR and protein measurement by western blotting or ELISA. Following treatment, cells were evaluated for clonogenic activity, apoptosis-associated caspase-3 activity and phospho-p53 levels, as described in the corresponding assay sections.

### MYC chromatin immunoprecipitation and qPCR

MYC chromatin occupancy was assessed using the Magnify Chromatin Immunoprecipitation kit (Invitrogen), following the manufacturer’s instructions and our previously described approach (23). Cells were fixed with 1% formaldehyde for 15 min at 37°C, and chromatin was sonicated to generate DNA fragments of approximately 100–600 bp. Chromatin preparations were immunoprecipitated using anti-MYC antibody, with a host- and isotype-matched IgG control processed in parallel. Recovered DNA was analyzed by SYBR Green qPCR using human EpiTect ChIP primer assays targeting regulatory regions of HIF2A, NANOG, SOX2 and OCT4. An off-target genomic region served as a negative control. Enrichment was calculated using the percentage-input method, with 1% of the starting chromatin retained as input.

### Assessment of Bacterial Burden, VBNC Fraction, and ESPSN Resuscitation

Infection and dormancy assays were performed using the two-compartment Boyden chamber platform maintained under serum-free hypoxia (1% O_2_). Following 72-h exposure of lower-compartment BM stem cells to 4 *μ*M cisplatin and drug washout (day 0 of infection), cells were challenged for 8 h with *Mycobacterium tuberculosis* (H37Rv, MOI 5:1) or *F. nucleatum* (MOI 50:1) in 5% MSC-qualified FBS. For *Mtb*, cultures were treated on day 2 with amikacin (200 *μ*g/mL, 3 h) to eradicate extracellular bacilli. Cells were cultured for 14 days under 1% O_2_ with or without cisplatin-induced altruistic BM-MSC CM (ASC-CM). At day 14, cells were washed and lysed in 0.1% Triton X-100. For *Mtb*, absolute bacillary DNA copy numbers were determined by TaqMan qPCR. Lysates were plated directly on Middlebrook 7H10 agar to quantify spontaneous CFUs or resuscitated by 4-day pre-incubation in liquid 7H9 containing 50% (v/v) sterile early stationary phase supernatant (ESPSN) prior to plating to yield total CFUs. The dormant, viable but non-culturable (VBNC) fraction (∼60%) was calculated by subtracting spontaneous CFUs from total resuscitated CFUs. For *F. nucleatum*, culturable colonies displaying characteristic opalescent morphology were scored anaerobically on Brucella blood agar after 48-72 h, while persistent non-culturable dormancy was quantified by 16S rRNA RT-qPCR normalized to *GAPDH*.

### Hematopoietic Colony Inhibition and Toxicant Screening

BM-MNCs were cultured *in vitro* in methylcellulose media for 2 weeks (day 14) and 4 weeks (day 28) as previously described (5). Cultures were exposed to environmental toxicants at the following concentrations: Aflatoxin B1 (AFB1, 1 *μ*M), PeCDF (2,3,4,7,8-PeCDF, 0.1 *μ*M), glyphosate (100 *μ*M), benzo[a]pyrene (15 *μ*M), DMBA (1 *μ*M), PFOS (50 *μ*M), Aldrin (30 *μ*M), 2,3,7,8-TCDD (0.1 *μ*M), HCBZ (20 *μ*M), DDE (30 *μ*M), sodium arsenite (5 *μ*M), mercuric chloride (3 *μ*M), cadmium chloride (10 *μ*M), and 4-NQO (4-nitroquinoline 1-oxide, 1 *μ*M), alongside matched controls. Toxicants were obtained from the laboratory of Dr. Gideon Koren, The Hospital for Sick Children, Toronto. 12-O-tetradecanoylphorbol-13-acetate (TPA, 0.1 *μ*M) was also evaluated for colony blast expansion at day 14 and colony counts at day 28. The combined screening criterion was defined as approximately 50% reduction in total colony formation relative to matched controls and more than 25% loss of CFU-GEMM colonies following 4 weeks of culture (5).

### CFU-GEMM Colony Isolation and TUNEL Apoptosis Assay

Following 4 weeks of culture, CFU-GEMM colonies were isolated, dissociated into single cells, and subjected to a TUNEL assay to determine the percentage of apoptotic cells, following a previously developed protocol (5). Cisplatin (2 *μ*M) served as a reference treatment for inducing apoptosis in CFU-GEMM cells.

### Statistical Analysis

All quantitative data are presented as mean ± standard deviation (SD) from at least three independent biological experiments (*n* ≥ 3) unless otherwise indicated. Clonogenic hematopoietic colony counts (CFU-GM, CFU-GEMM, BFU-E) and CFU-F frequencies were enumerated in duplicate or triplicate plates per experimental condition. Limiting dilution LTC-IC frequencies were calculated by Poisson statistics using maximum likelihood estimation with L-Calc software (STEMCELL Technologies) or ELDA (Extreme Limiting Dilution Analysis). Continuous variables between two experimental groups (e.g., control vs. cisplatin-treated viable cell numbers, or CD271^+^/ABCG2^+^ vs. CD271^+^/ABCG2^−^ cell expansion) were compared using a two-tailed Student’s unpaired or paired *t*-test where appropriate. Multiple group comparisons (e.g., relative gene expression across multiple ASC-associated targets or multi-factor secretome profiling by ELISA/HPLC) were performed using one-way or two-way analysis of variance (ANOVA) followed by Dunnett’s or Tukey’s post-hoc multiple comparison tests. Normalized foldchange and percentage datasets were log-transformed prior to parametric analysis when variance heterogeneity was detected. A *P* value <0.05 was considered statistically significant (*P<0.05, **P<0.01). GraphPad Prism (version 9.0 or higher) was used for all statistical computations and graphical rendering.

## Results

### Selective hematopoietic cytoprotection and reduced phospho-p53 positivity in mixed bone marrow cultures

Our investigation originated from studies of selective squalene-mediated protection against cisplatin-induced hematopoietic injury (5). In those experiments, healthy donor-derived BM-MNCs were plated at 5 × 10⁴ cells per culture in methylcellulose containing cisplatin with or without squalene. During four weeks of culture, we examined persistent CFU-GEMM colonies and observed foam cells within these colonies [(5); Figure 5]. MSC-like adherent cells were also observed at the bottom of the methylcellulose-containing dishes (data not shown), suggesting that stromal populations persisted alongside hematopoietic progenitors.

Parallel experiments with neuroblastoma colonies demonstrated that squalene did not protect the malignant cells against cisplatin toxicity (5); Figures 6–7 and Table 1). This selective protection prompted us to propose that differences in the p53-mediated stress response might contribute to the contrasting responses of normal bone marrow-derived and malignant cells, as discussed in our earlier report (5). We also sought to investigate whether squalene could support a protective response within the mixed bone marrow population, building on the stem cell niche defense framework proposed in *The Science Behind Squalene* (4), their Figure 14.

To investigate these possibilities, we developed a mixed bone marrow–neuroblastoma culture system using serum-free medium supplemented with platelet lysate and growth factors (Phase I BM-MNC culture, Method). The culture conditions were selected to support stromal and hematopoietic populations, while 0.25% methylcellulose helped maintain discrete neuroblastoma colonies for subsequent removal. BM-MNCs were maintained for 48 h before the addition of 20 separately generated SH-SY5Y colonies grown in methycellulose media (5), followed by one week of exposure to 2 µM cisplatin with or without 25 µM squalene. MSC-like cells appeared and expanded in the cisplatin–squalene-treated cultures (Figure 1A).

**Figure 1.**
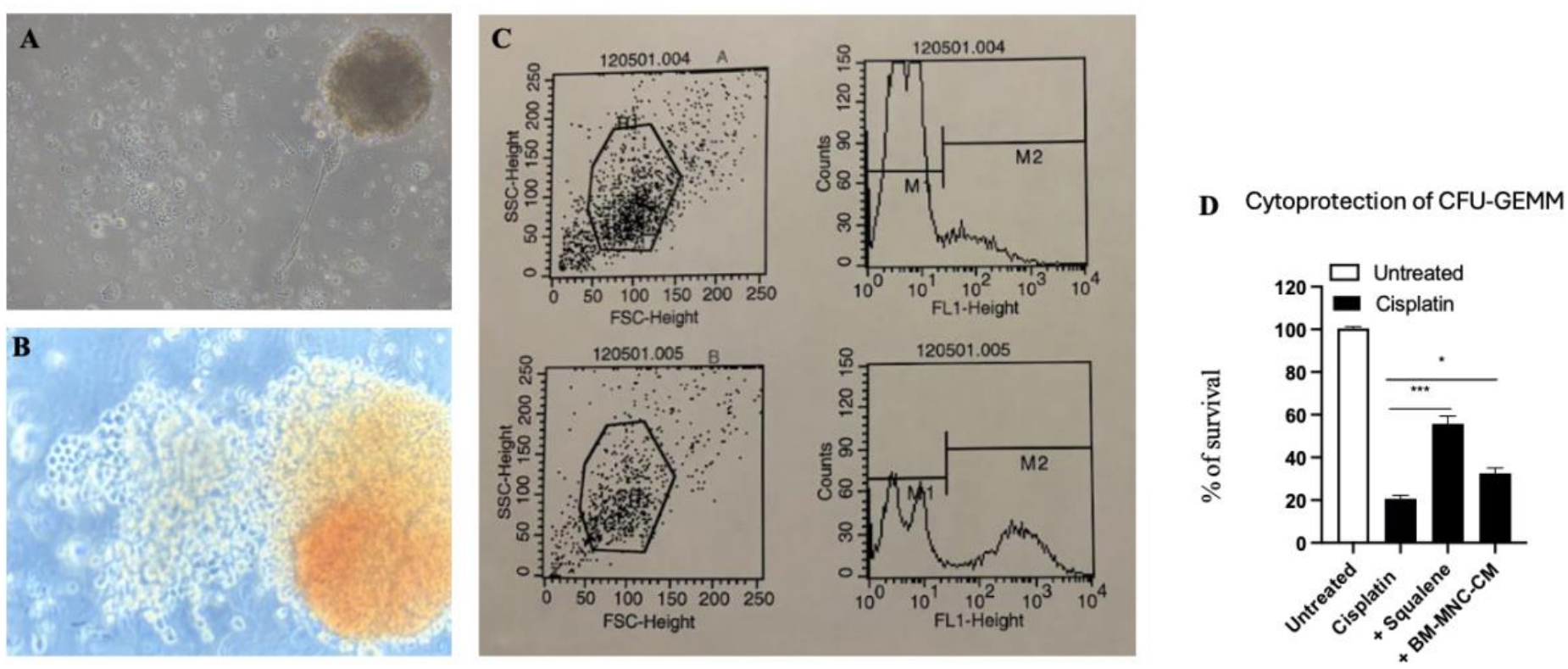
Selective hematopoietic cytoprotection and reduced phospho-p53 positivity in cisplatin–squalene-treated mixed bone marrow cultures. (A) Human bone marrow mononuclear cells (BM-MNCs) were maintained for 48 h in serum-free, platelet lysate-supplemented naïve MSC medium before addition of 20 methylcellulose-derived SH-SY5Y neuroblastoma colonies. Co-cultures containing 1% methylcellulose were treated with 2 µM cisplatin and 25 µM squalene for one week, after which neuroblastoma colonies were removed. The representative image shows the appearance and expansion of MSC-like cells during treatment. (B) Representative CFU-GEMM colony formed after transfer of the recovered BM-MNC-derived population to methylcellulose, demonstrating retained multilineage hematopoietic colony-forming activity. Cultures yielded 15 ± 4 CFU-GEMM colonies per 5 × 10⁴ BM-MNCs, comparable to the colony yield reported previously (ref. 5, their Figure 3). (C) Representative flow-cytometric analysis of phospho-p53 in Lin-/CD133+ cells recovered from BM-MNC co-cultures after removal of neuroblastoma colonies. Upper plots, Lin-/CD133+ cells; lower plots, Lin-/CD133- cells. Left plots show forward- and side-scatter gates; right plots show phospho-p53 fluorescence, with M2 indicating the positive region. Approximately 6% of Lin⁻/CD133⁺ cells were phospho-p53-positive, compared with approximately 24% of Lin⁻/CD133⁻ cells (P < 0.05; n = 3 independent experiments). (D) Cytoprotection of CFU-GEMM colonies against 4 µM cisplatin exposure by squalene or BM-MNC-conditioned medium. Conditioned medium was collected from cisplatin–squalene-treated co-cultures after removal of neuroblastoma colonies and incubation of the remaining BM-MNC-derived cells in fresh serum-free medium for 24 h. Cytoprotection was assessed using the colony-survival assay described previously (ref. 5, their Figure 5). Colony survival is expressed relative to untreated cultures, assigned a value of 100%. Open bar, untreated control; black bars, cisplatin-containing conditions. Data are presented as mean ± SEM from three independent experiments. For panel D, *P < 0.05 and ***P < 0.001.

After removal of the neuroblastoma colonies, the recovered BM-MNC-derived population retained multilineage hematopoietic colony-forming activity, yielding 15 ± 4 CFU-GEMM colonies per 5 × 10⁴ BM-MNCs following transfer to methylcellulose (mean ± SEM; n = 3 independent experiments; Figure 1B). This yield was comparable to that reported previously (ref. 5, their Figure 3). CFU-F numbers increased approximately twofold, supporting expansion of the stromal progenitor population. To investigate whether p53 is differentially activated in stem cells vs cancer cells, as per our proposed hypothesis (5), BM-MNCs were subjected to immunomagnetic sorting to isolate the Lin-/CD133+ population enriched in both HSCs and MSCs. The CD133 marker is rarely expressed in SH-SY5Y cells, allowing this marker-based sorting to remove any cancer cells that might have been migrated from the malignant colonies. The sorted Lin-/CD133+ cells were fixed and subjected to phospho-p53 (serine 15) staining for flow cytometry. Flow-cytometric analysis of recovered Lin-/CD133+ BM-MNC-derived cells showed that approximately 6% were phospho-p53-positive following cisplatin–squalene treatment, compared with approximately 24% positivity in the Lin-/CD133- fraction (Figure 1C). The SH-SY5Y cells showed a similar 25% phospho-p53 positive cells (data not shown). The stem cell compartment was therefore associated with an approximately fourfold lower phospho-p53-positive fraction (P < 0.05; n = 3 independent experiments) in the squalene plus cisplatin treatment group. We also noted that the cisplatin-alone treatment also exhibited differential p53-phospho expression in Lin-/CD133+ vs Lin-/CD133- cells (data not shown), suggesting that stem cell niche defense may involve p53 suppression. These preliminary results eventually promoted us to discover the transient p53-deficient ASC state in human ES cells (1).

To further investigate the selective cytoprotection of squalene, we performed a separate four-week colony-survival assay using 4 µM cisplatin as previously described (5); Figure 5), where CFU-GEMM colonies were counted. The CFU-GEMM colony numbers were reduced by approximately 75% with cisplatin alone, compared with approximately 30% with cisplatin plus squalene, relative to untreated controls (Figure 1D). By contrast, SH-SY5Y colony numbers, which were 28 ± 8 in untreated controls, decreased by approximately 52% following cisplatin exposure, and squalene supplementation did not reverse this reduction. We speculated that the p53-suppressed stem cell fraction secreted cytoprotective factors that protected the remaining CFU-GEMM-forming progenitors, and that squalene supplementation acted on this axis rather than promoting the low-p53 state itself.

To assess this putative transferable cytoprotective activity, neuroblastoma colonies were removed from cisplatin (4 µM) squalene treated co-cultures of one week (Figure 1A), and the remaining BM-MNC derived cells were maintained in fresh serum-free medium for 24 h. The resulting CM partially protected CFU-GEMM colonies against a separate 4 µM cisplatin challenge (Figure 1D). The conditioned medium contained 3-4 higher GSH level than the conditioned media obtained from the BM-MNC treated with cisplatin alone. We also measured the level of Vascular Endothelial Growth Factor (VEGF), which, during 2002-2003 (when we conducted this experiment) was known to exert autocrine cytoprotection to HSCs (26). We found that the conditioned medium also contained 2-fold higher VEGF levels (p<0.05, n= 4 independent experiments) than medium conditioned by equivalent numbers of cancer cells dissociated from SH-SY5Y neuroblastoma colonies or, in separate co-culture experiments, HOS osteosarcoma colonies. These observations prompted further investigation of VEGF-associated cytoprotection and chemotherapy resistance. Related studies were presented at the AACR annual meetings in 2002 and 2003, examining VEGF secretion in neuroblastoma and the effects of combining chemotherapy with VEGF inhibition in osteosarcoma, respectively (27, 28). Subsequent work demonstrated that a hypoxia-driven VEGF/Flt1 autocrine loop supported neuroblastoma cell survival and drug resistance through ERK1/2 signaling and interaction with HIF-1α (29).

Together, these observations associated selective hematopoietic protection with reduced phospho-p53 positivity and transferable cytoprotective activity in mixed bone marrow cultures. They motivated subsequent experiments in defined stromal and hematopoietic populations to investigate the cellular basis of stem cell niche defense.

*Data represent mean ± SD. Phenotype and CFU-F values were originally reported in Ref. 5 and 14.. *CFU-F assays were performed using sorted CD271⁺/CD45⁻ cells. LTC-IC activity is expressed as the mean number of LTC-ICs per 10⁵ CD34⁺ cells, calculated from four independent limiting-dilution experiments (mean, 39 LTC-ICs per 10⁵ CD34⁺ cells)*.

The VEGF secretion by the BM-MNCs also motivated investigation of how secreted survival factors contribute to protection in normal bone marrow cultures and resistance in malignant cells.

### Purified BM-MSCs retain viability but do not reproduce mixed-culture cytoprotection

The expansion of MSC-like cells in the mixed BM-MNC cultures described above (Figure 1) prompted us to examine whether purified BM-MSCs could independently reproduce the protective response. The initial seven-day BM-MNC preculture supported MSC expansion and enabled immunomagnetic isolation of CD271⁺/CD133⁺/CD45⁻ cells for these experiments.

Purified BM-MSCs were maintained in serum-free naïve MSC medium supplemented with platelet lysate and growth factors, including SCF and TPO, and plated in fibronectin-coated 48-well plates. Following exposure to 4 µM cisplatin or vehicle for 72 h, viable cell yields were 117.3 ± 6.8% and 101.3 ± 3.1%, respectively, relative to the common pretreatment reference assigned a value of 100% (Figure 2A). Trypan blue exclusion indicated that more than 92% of recovered cells were viable in both groups. Thus, cisplatin exposure did not reduce viable cell recovery under these culture conditions.

**Figure 2.**
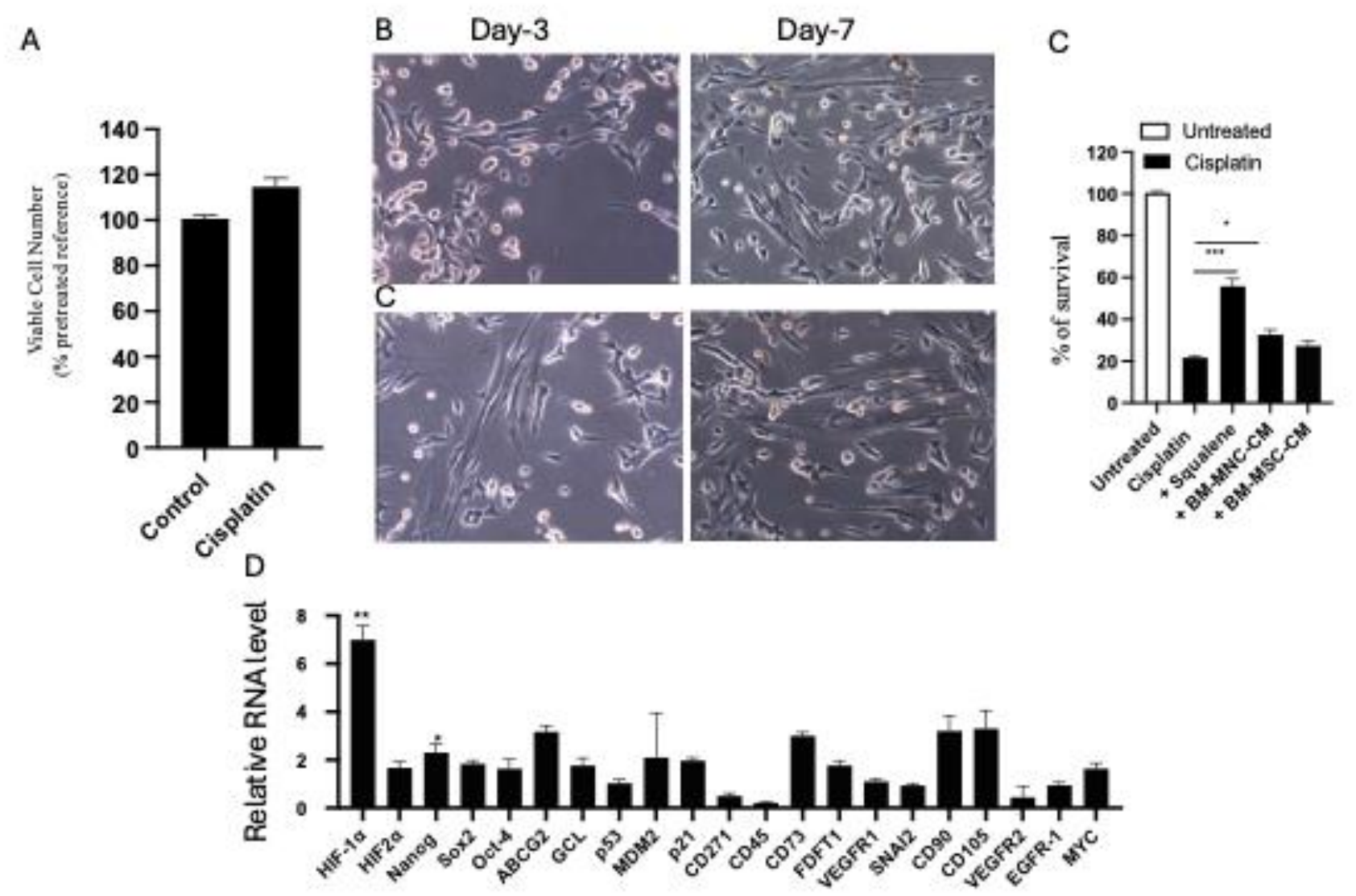
Purified adherent human BM-MSCs retain viability after cisplatin exposure but do not sustain naïve stemness or confer significant transferable hematopoietic cytoprotection. (A) Viable cell yield of purified CD271^+^/CD133^+^/CD45^−^ BM-MSCs cultured on fibronectin-coated 48-well plates in naïve MSC medium and exposed to 4 μM cisplatin or vehicle control for 72 h. Cell counts were quantified by trypan blue exclusion and normalized to the common pretreatment reference (assigned as 100%). Viable cell yields at 72 h were 101.3 ± 3.1% in vehicle-treated controls and 117.3 ± 6.8% in cisplatin-treated cultures, with membrane-integrity viability exceeding 92% in both groups. (B) Representative phase-contrast images of purified adherent BM-MSCs at day 3 and day 7 under vehicle control (upper panels) and 4 μM cisplatin treatment (lower panels). Both groups maintained heterogeneous adherent populations containing elongated, spindle-shaped cells and broader, flattened cells without overt morphological degeneration. (C) Transferable hematopoietic cytoprotection assessed in the 4-week methylcellulose CFU-GEMM colony-survival assay under 4 μM cisplatin challenge. Conditioned medium from purified adherent BM-MSCs (+BM-MSC-CM) failed to confer statistically significant protection against cisplatin-induced colony loss, in contrast to exogenous squalene (∗∗∗ P < 0.001) and conditioned medium harvested from mixed bone marrow mononuclear cell cultures (+BM-MNC-CM; ∗ P < 0.05). Open bar indicates untreated control (100%); black bars indicate cisplatin-treated conditions. (D) Quantitative real-time PCR (qPCR) profile of day-7 cisplatin-exposed purified adherent BM-MSCs expressed relative to untreated controls. While HIF1A (∗∗ P < 0.01) and NANOG (∗ P < 0.05) were elevated and conventional stromal markers (CD73, CD90, CD105) increased, key altruistic stem cell (ASC) and naïve niche regulators— including HIF2A, GCL, MDM2, FDFT1, CD271, and MYC—showed no significant induction, confirming that isolated adherent BM-MSCs fail to engage the full ASC defense program. Data represent mean ±SD fromn = 3independent experiments;∗ P < 0.05,∗∗ P < 0.01, ∗∗∗ P < 0.001.

Phase-contrast microscopy showed heterogeneous adherent populations containing elongated, spindle-shaped cells and broader, flattened cells. These morphological features were retained in cisplatin-exposed cultures at days 3 and 7 (Figure 2B). However, conditioned medium from purified BM-MSC cultures also failed to confer statistically significant protection against a separate 4 µM cisplatin challenge in the CFU-GEMM colony-survival assay (Figure 2C). Notably, survival of the purified MSCs did not coincide with sustained maintenance of naïve stemness-associated characteristics or significant induction of the ASC-associated genes examined (Figure 2D). This contrasted with the significant cytoprotective activity of conditioned medium obtained from mixed BM-MNC cultures and the protection afforded by exogenous squalene.

Together, these findings distinguished MSC survival during cisplatin exposure from acquisition of a functionally protective phenotype. They motivated reconstitution of a defined mixed culture containing 60% CD133⁺/CD271⁺/CD45⁻ MSCs and 40% CD133⁺ hematopoietic cells to investigate maintenance of niche-associated characteristics (Table 1).

Subsequent adaptation to a two-compartment Boyden chamber platform permitted separate analysis of stromal and hematopoietic responses while testing MSC-associated protection against cisplatin-induced injury.

### Serum-Free Suspension Maintains Naïve-Associated CD271⁺/CD133⁺ Phenotypes

Although purified adherent BM-MSCs survived cisplatin exposure, they did not sustain naïve-associated characteristics or generate conditioned medium with significant hematopoietic cytoprotective activity. In contrast, mixed BM-MNC cultures retained stromal and hematopoietic colony-forming activity and exhibited transferable protection (Figures 1–2). These findings prompted us to investigate whether a defined stromal–hematopoietic suspension culture could maintain the populations and phenotypic features needed for subsequent niche-defense experiments.

An initial seven-day BM-MNC preculture supported MSC expansion, providing sufficient cells for immunomagnetic separation and reconstitution at defined proportions. Cultures containing 60% CD133⁺/CD271⁺/CD45⁻ MSCs and 40% CD133⁺ hematopoietic cells were then maintained for an additional 14 days in serum-free hypoxic suspension supplemented with SCF, TPO and Flt3-L. During this maintenance period, designated Phase 2, phenotype retention was evaluated against cultures containing 20% FBS.

Multiparameter flow cytometry after Phase 2 showed retention of CD271 and CD133 under serum-free conditions (Table 1). CD271 was expressed by 92.7 ± 3.6% of cells, accompanied by an approximately twofold expansion of CD271⁺ BM-MSCs, compared with 11.0 ± 4.3% CD271 positivity in the serum-containing cultures. CD133 positivity was similarly maintained at 73.0 ± 8.5% under serum-free conditions, compared with 8.0 ± 2.1% in the presence of FBS. These phenotypic findings were reported previously (Ref. 13-14; mean ± SD; n = 5).

CD45 was detected on 24.0 ± 9.7% of the serum-free population, consistent with retention of a hematopoietic component. The proportions expressing CD105, CD73 and CD90 were lower under serum-free conditions—47.7%, 56.3% and 21.0%, respectively—than in serum-containing cultures, where the corresponding values were 84.4%, 75.0% and 73.5%. VEGFR2 expression was low (2.0 ± 1.2%), providing little evidence of a substantial VEGFR2-positive endothelial population. ABCG2 and HIF-2α were detected in 24.0 ± 19.6% and 20.0 ± 17.2% of serum-free cells, respectively. *OCT4* transcripts were undetectable under either condition. Together, these findings supported maintenance of selected naïve-associated stromal features within a mixed stromal–hematopoietic population, providing a phenotypic basis for subsequent functional niche-defense experiments.

### Retention of Mesenchymal, Multilineage Hematopoietic and Long-Term Culture-Initiating Activity

Functional assays demonstrated retention of both stromal and hematopoietic colony-forming activity. CFU-F assays using sorted CD271⁺/CD45⁻ cells yielded means of 4,349 colonies per 10⁶ assayed cells under serum-free conditions and 3,910 colonies per 10⁶ cells in the serum-containing comparison [Table 1; (13, 14)].

Hematopoietic colony assays performed on cells recovered from serum-free cultures generated a mean of 92 CFU-GM and 26 CFU-GEMM colonies per 10,000 plated cells, corresponding to colony-forming frequencies of 0.92% and 0.26%, respectively. CFU-GEMM represented approximately 22% of the combined CFU-GM and CFU-GEMM colonies, with a GEMM-to-GM ratio of approximately 1:3.5 after three weeks of cumulative ex vivo culture.

Limiting-dilution LTC-IC assays demonstrated retention of primitive hematopoietic initiating activity, yielding a mean of 39 LTC-ICs per 10⁵ CD34⁺ cells across four independent experiments. In comparison, cultures maintained in 20% FBS exhibited fewer than one LTC-IC per 10,000 CD34⁺ cells, indicating substantially lower long-term culture-initiating activity. Together, these findings demonstrated maintenance of stromal clonogenicity, multilineage hematopoietic progenitors and primitive hematopoietic initiating activity within the defined mixed-culture system.

Additional exploratory cultures maintained at 1%, 2% or 5% O₂ showed increased HIF-1α and stemness-associated marker expression and retention of CD271⁺/CD45⁻ cells without platelet lysate supplementation (data not shown). Collectively, the phenotypic and functional findings supported use of the defined mixed-culture system to maintain stromal progenitors and primitive hematopoietic activity for subsequent niche-defense assays.

### A stem cell niche defense assay for assessing MSC support of hematopoietic recovery against cisplatin toxicity

Considering that the CM of the cisplatin-treated MSCs showed cytoprotection to HSC progenitors, we reasoned that some of the MSCs may activate the ASC niche defense and secrete cytoprotective factors to protect MSCs. These cytoprotective factors may be squalene and GSH, as we previously found their cytoprotective role to HSCs against cisplatin induced toxicity. Noted that the M-ASC phenotype we previously characterized in lung and BM are highly enriched in the CD271+/ABCG2+/CD45- cell population.

Therefore, we next examined MSC-associated hematopoietic support using a two-compartment stem cell niche defense assay. MSCs were maintained as non-adherent spheroids in poly-HEMA-coated upper inserts, separated from HSCs in the lower compartment by a 0.4 µm-pore membrane. Both compartments underwent 4 µM cisplatin exposure for 72 h, followed by washout. During cisplatin-free recovery, HSCs were cultured in methylcellulose in the lower compartment, with or without continued MSC support from the upper insert (Figure 3A). In one group, cisplatin 4 um was added in the bottom chamber for the continuous long-term toxicity assessment as done previously (5).

**Figure 3.**
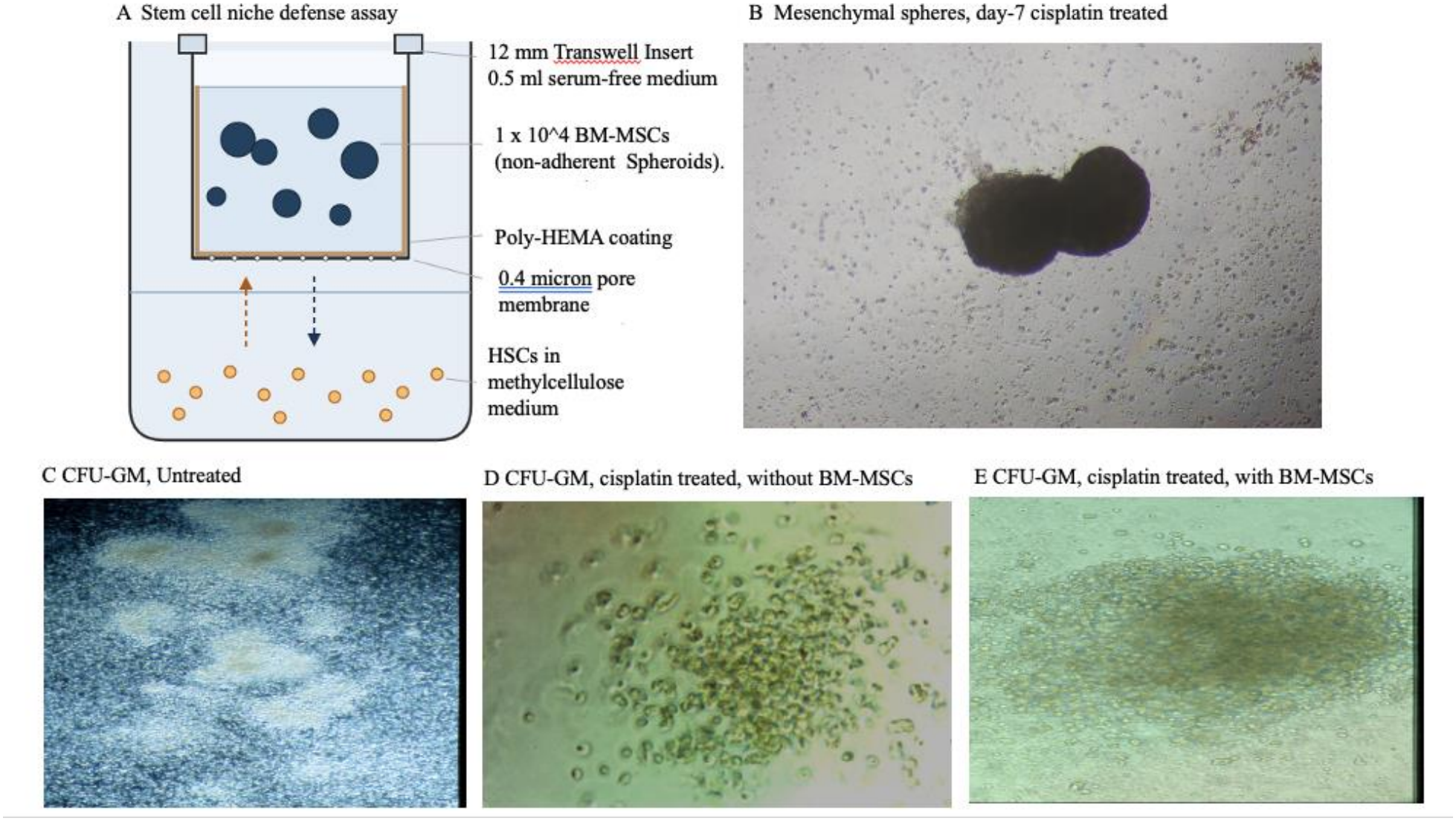
A two-compartment non-contact stem cell niche defense assay evaluating BM-MSC-mediated protection of hematopoietic stem/progenitor cells following cisplatin exposure. A. Schematic of the two-stage Boyden chamber niche defense assay designed to examine stromal cytoprotection of hematopoietic stem/progenitor cells (HSPCs) without direct cell–cell contact. Upper inserts (12 mm diameter; 0.4 μm pore polycarbonate membrane) were coated with poly(2-hydroxyethyl methacrylate) (poly-HEMA) to prevent cell attachment and maintain non-adherent stromal spheroids. Approximately 1 × 10^4^ CD133^+^/CD271^+^ BM-MSCs were seeded in the upper insert in 0.5 mL serum-free naïve MSC medium and pre-cultured for 3–4 days, while purified human Lin^−^/CD34^+^/CD38^−^/CD90^+^ HSCs (5 × 10^3^ cells) were placed in the lower compartment. Both compartments were challenged simultaneously with 4 μM cisplatin for 72 h, followed by thorough drug washout. During the 14-day cisplatin-free recovery phase illustrated here, HSCs were transferred into MethoCult M3134 methylcellulose medium in the lower chamber while washed BM-MSC spheroids were maintained in 0.5 mL serum-free liquid medium in fresh poly-HEMA-coated upper inserts, permitting bidirectional soluble-factor exchange across the 0.4 μm membrane. B. Representative phase-contrast image showing two closely apposed, compact MSC spheroids on day 7 after 72 hours of cisplatin exposure. C–E. Representative day-14 CFU-GM colony morphology in the lower methylcellulose compartment across experimental recovery arms: (C) uninjured vehicle-treated control HSCs; (D) cisplatin-exposed HSCs cultured during recovery beneath a cell-free upper insert (without BM-MSC support); and (E) cisplatin-exposed HSCs co-cultured during recovery beneath cisplatin-exposed BM-MSC spheroids in the upper insert. Upper-chamber BM-MSC support promoted substantially larger, denser CFU-GM colony outgrowth (E) compared with unsupported cisplatin-injured HSCs (D); corresponding quantitative colony recovery data are reported in Sandhya et al. Ref. 22. (Front. Immunol., 2026, Figure 8A–B).

Compact, closely apposed MSC spheroids were visible on day 7 from the start of cisplatin exposure (Figure 3B). The CFU-F of the cisplatin-treated BM-MSCs showed no overt toxicity (data not shown). Analysis of individual HSCs progenitor subsets in the bottom chamber revealed marked differential susceptibility: **Committed Progenitors (CFU-GM and BFU-E):** Actively cycling progenitors exhibited severe early vulnerability. Post-cisplatin CFU-GM formation was reduced to <5% of control levels, while BFU-E retention was suppressed to 10%-15% of control. quantitative hematopoietic colony recovery is presented in Figure 8A, B of Sandhya et al (22).

Additionally, in the group, where cisplatin was further added in the bottom chamber, showed the toxicity to CFU-GEMM (65% reduction in colony numbers), which was protected by the presence of BM-MSCs in the upper chamber (data not shown).

Representative day-14 images show CFU-GM colony morphology in untreated cultures, cisplatin-exposed cultures without MSC support during recovery, and cisplatin-exposed cultures maintained with previously exposed MSCs during recovery (Figure 3C–E). The BM-MSC-supported condition (BM-MSCs in the upper chamber) showed more extensive colony outgrowth of CFU-GM (Figure 3E) relative to the CFU-GM (Figure 3D) without MSC support. These phenotypic differences indicate the potential cytoprotection of hematopoietic progenitors by BM-MSCs secreted factors released from the upper chamber.

We noted that the Multipotent primitive CFU-GEMM were comparatively preserved following acute 72-h exposure to cisplatin, retaining ∼75% of control output; quantitative hematopoietic colony recovery is presented in Figure 8A, B of Sandhya et al (22). However, in the other treatment group, where cisplatin was further added in the bottom chamber for long-term toxicity, CFU-GEMM showed mean 68% reduction in colony numbers, when the upper chamber remained empty. Whereas the presence of BM-MSCs in the upper chamber showed only mean 24% reduction in CFU-GEMM colonies (p<0.05, n = 3 independent experiments). These results indicate that BM-MSC spheroids in the upper chamber exerted cytoprotection to hematopoietic progenitors during both acute and long-term platinum toxicity.

These results compared to the Figure 1 results indicate that the presence of both the MSCs and HSC progenitors in the same culture system, either as BM-MNCs (5), or separated by Boyden chambers activates a cytoprotective mechanism of stem cell niche defense, as previously proposed (4). Hence, we characterized the cytoprotective phenotypes as described below.

### Transient expansion and morphological changes in post-cisplatin spheroid-derived MSCs

Our work on pathogen-induced altruistic reprogramming indicates that MSCs undergoing altruistic reprogramming can be enriched in ABCG2 - expressing compartment (2).

These sorted cells exhibit ASC characteristics including transient expansion, upregulation of ASC-related genes, transient suppression of p53, secretion of GSH and other cytoprotective factors. After two weeks, these MSCs exhibit spontaneous apoptosis and activation of p53, and consequent apoptosis, senescence, and growth arrest (2).

Previously, we proposed that p53 exerted stress response may be involved in the selective cytoprotection of normal BM-MNCs vs cancer cells (5), and using the monolayer assay, recovered the p53 deficient CFU-GEMM colony derived foam cells (5) as well as p53 deficient MSCs (not shown). Here, we have revisited these experimental results to further explore the p53 deficient MSCs in post-cisplatin treatment.

### Transient expansion and morphological changes in post-cisplatin spheroid-derived MSCs

Our work on pathogen induced altrusitc reprogramming indicates that the MSCs undergoing altruistic reprogramming can be enriched in ABCG2 expressing compartment (2). These sorted cells exhibit ASC characteristics including transient expansion, upregulation of ASC-related genes, transient suppression of p53, secretion of GSH and other cytoprotective factors. After two weeks, these MSCs exhibit spontaneous apoptosis and activation of p53, and consequent apoptosis, senescence, and growth arrest (2). Previously, we proposed that p53 exerted stress response may be involved in the selective cytoprotection of normal BM-MNCs vs cancer cells (5), and using the monolayer assay, recovered the p53 deficient CFU-GEMM colony derived foam cells (5) as well as p53 deficient MSCs (not shown). Here, we have revisited these experimental results to further explore the p53 deficient MSCs in post-cisplatin treatment.

To characterize the MSC population following co-culture with HSCs (Figure 3A), cells recovered from the upper-compartment spheroids were immunomagnetically separated into CD271⁺/ABCG2⁺/CD45⁻ and CD271⁺/ABCG2⁻ cells. Cells were transferred to adherent culture in naïve MSC expansion medium containing growth factors and 5% platelet lysate. Growth was monitored using Alamar Blue fluorescence, converted to estimated cell numbers using a human BM MNC standard curve.

The ABCG2⁺ population exhibited greater expansion than the ABCG2⁻ cells, with estimated cell numbers increasing through the intermediate observation period before declining markedly toward day 21 (Figure 4A). At day 7, elongated, spindle-shaped cells formed densely packed, locally parallel bundles and curved, whorl-like arrangements. By day 14, elongated cells were interspersed among broadly spread, flattened or multipolar cells with conspicuous cytoplasmic granularity. Numerous cells became non-adherent between days 19 and 21. The remaining day-21 adherent population contained broadly spread polygonal or stellate cells, residual spindle-shaped cells and intervening cell-free spaces (Figure 4B).

**Figure 4.**
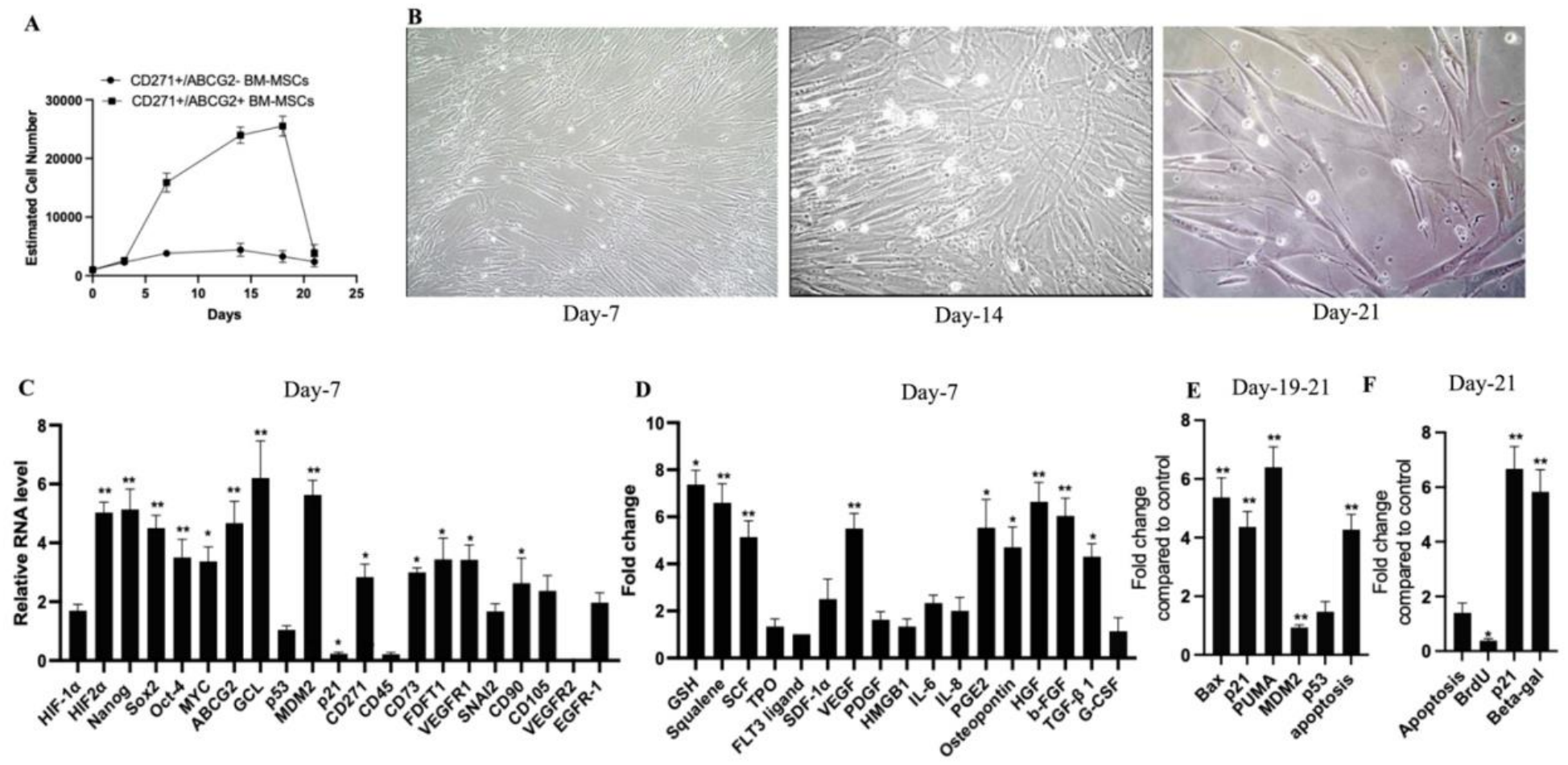
Transient expansion, ASC-associated activity, and late cell-fate changes in cisplatin-exposed human BM-MSCs. MSCs exposed to 4 µM cisplatin for 72 h in the non-contact co-culture system (Figure 3) were recovered from the upper compartment and maintained in adherent culture. **A.** Growth kinetics of immunomagnetically separated CD271⁺/ABCG2⁺/CD45⁻ MSCs and the CD271⁺/ABCG2⁻ comparator population, monitored by Alamar Blue. The ABCG2⁺ population expanded further, then declined markedly toward day 21. **B.** Representative phase-contrast images of CD271⁺/ABCG2⁺/CD45⁻ cells at days 7, 14 and 21, showing progression from densely packed spindle-shaped bundles to broadly spread polygonal and stellate cells with intervening cell-free spaces. Numerous cells became non-adherent between days 19 and 21. **C.** Relative RNA expression of ASC-associated genes and cell-identity markers in day-7 cells by qPCR, relative to untreated CD271⁺/ABCG2⁺ MSC controls. **D.** Extracellular GSH, squalene, cytokines and growth factors in day-7 conditioned medium, as fold change over untreated controls collected and normalized identically (control concentrations, Methods). **E.** Expression of BAX, CDKN1A/p21, BBC3/PUMA, MDM2 and TP53, and caspase-3 activity, in floating cells collected between days 19 and 21 and analyzed separately from the adherent fraction. Caspase-3 activity was ∼fivefold higher than in untreated controls (2.2 U/mL per 10⁶ cells). **F.** Caspase-3 activity, BrdU incorporation, p21 and senescence-associated β-galactosidase activity in day-21 adherent survivors, supporting a senescence-associated phenotype. In C and D, the same-day CD271⁺/ABCG2⁻ population showed a similar pattern, and day-14 values were comparable to day 7 (data not shown). Abbreviations: GCL, glutamate–cysteine ligase (GSH synthesis); FDFT1, farnesyl-diphosphate farnesyltransferase 1 (squalene synthesis). Data are mean ± [SEM] from n = 3 independent experiments.

### ASC associated gene expression and extracellular squalene accumulation

The qPCR of day-7 cisplatin-exposed CD271⁺/ABCG2⁺/CD45⁻ MSCs revealed increased expression of HIF2A, NANOG, SOX2, OCT4, MYC, ABCG2, GCL and MDM2 relative to untreated CD271⁺/ABCG2⁺ MSC controls, accompanied by reduced CDKN1A/p21 expression (**P<0.01). TP53 transcript expression remained near the untreated reference level (Figure 4C). A similar pattern of ASC-associated gene expression was observed at day 14 (data not shown). In-Cell Western analysis of post-cisplatin spheroid cells demonstrated characteristic p53–MDM2 oscillatory dynamics (data not shown).

For secretome analysis, CM was collected over 24 h at 1 × 10⁵ cells/mL in serum-free naïve MSC medium retaining BSA, insulin, transferrin and Intralipid, without added SCF, TPO or platelet lysate. Day-7 CM from cisplatin-exposed MSCs contained elevated extracellular GSH and squalene, together with increases in selected cytokines and growth factors, including SCF, VEGF, PGE₂, osteopontin, HGF and bFGF ((*P<0.05, **P<0.01; Figure 4D). Similar secretory changes were observed at day 14 (data not shown).

### Distinct late responses in floating cells and adherent survivors

Floating cells collected between days 19 and 21 were analyzed separately from the remaining adherent population. Relative to untreated MSC controls maintained under corresponding conditions, the floating population showed increased expression of BAX, CDKN1A/p21 and BBC3/PUMA, together with elevated apoptosis-associated caspase-3 activity (**P<0.01; Figure 4E). Untreated control caspase-3 activity was 2.2 U/mL per 10⁶ cells. This result of differentiation or apoptosis of the cells after 2 weeks indicates the ASC reprograming (2).

We then investigated the fate of the residual adherent cells (Figure 4 B, Day-21).In the remaining adherent MSCs at day 21, BrdU incorporation was reduced, whereas p21 and senescence-associated β-galactosidase activity were increased relative to untreated controls (**P<0.01). Caspase-3 activity showed a smaller increase than in the floating population (Figure 4F). These findings support a senescence-associated phenotype in the adherent survivors, accompanying the loss of cells into the floating, apoptosis-associated fraction.

Together, Figures 1-4 document preserved early MSC viability, subsequent expansion and ASC associated secretory changes, and distinct late responses in floating and adherent populations. This characterization complements the hematopoietic recovery results reported by Sandhya et al. (22) and identifies squalene as part of the MSC response accompanying the niche defense assay.

### MSC-CM supports a stress-adapted CD34⁺/ABCG2⁺ hematopoietic population during prolonged cisplatin exposure

The experimental rationale arose from our earlier investigation of persistent cisplatin toxicity in methylcellulose cultures [(5), Figure 5]. After four weeks, CFU-GEMM colony survival was 16% in cultures containing 2 µM cisplatin, compared with 82% in untreated cultures. Squalene supplementation increased survival in the cisplatin-exposed group to 46%. These observations demonstrated persistent toxicity toward sustained multilineage colony-forming activity and suggested that squalene could support the survival of a residual hematopoietic population exhibiting stress-adaptive response. These observations led us to hypothesize that a p53-mediated stress response may be involved in the cytoprotection (Discussion section; (5).

**Figure 5.**
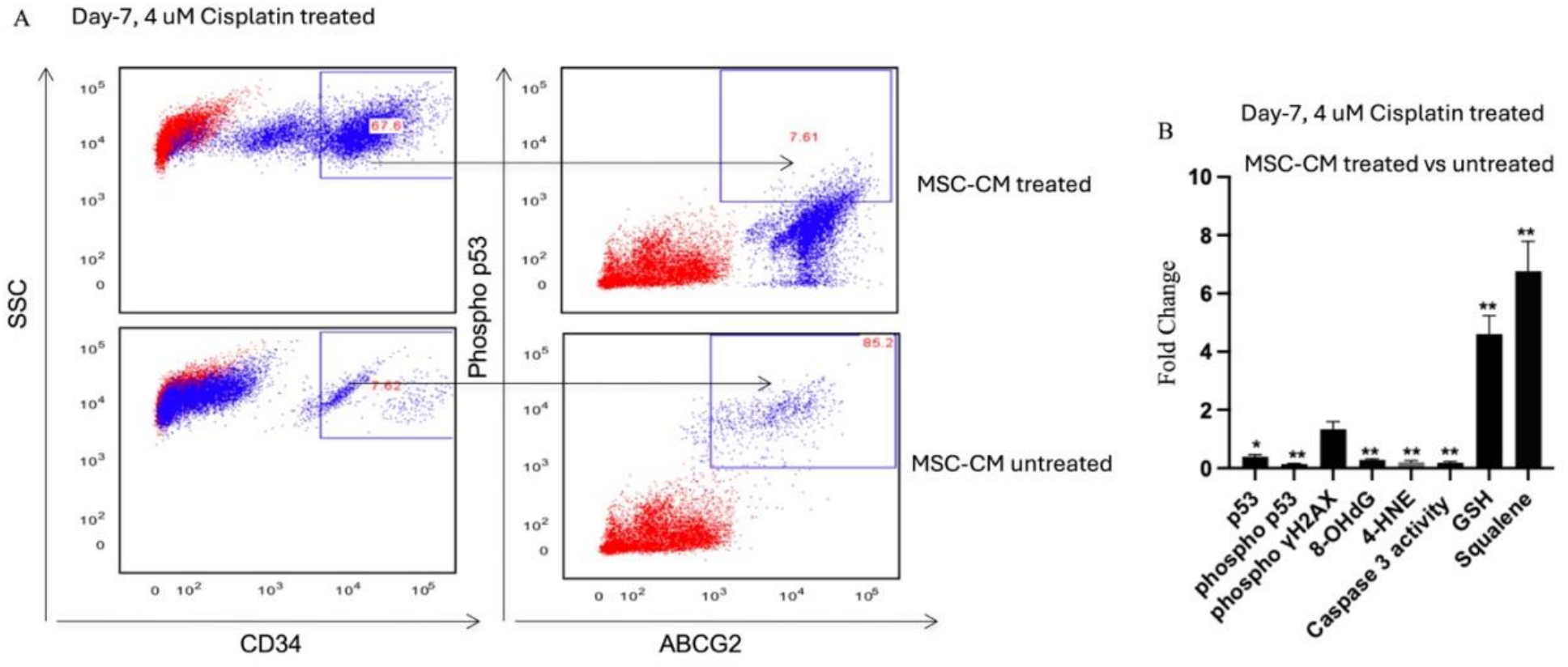
MSC-conditioned medium is associated with reduced oxidative injury and attenuated p53-associated signals in CD34⁺/ABCG2⁺ hematopoietic cells during prolonged cisplatin exposure. Following an initial 72-h exposure to 4 µM cisplatin, lower-compartment hematopoietic cells were cultured in methylcellulose containing re-added 4 µM cisplatin, supplemented with naïve MSC medium and a growth-factor cocktail lacking IL-3 and G-CSF. Cultures received conditioned medium from cisplatin-exposed MSCs characterized in Figure 4D (MSC-CM treated) or were maintained without it (MSC-CM untreated). No MSCs were present in the upper compartment. Analyses were performed on day 7 from the start of the initial cisplatin exposure. A. Representative flow-cytometry plots showing CD34 expression versus side scatter in the bottom-chamber population (left), followed by ABCG2 and phospho-p53 analysis within the preceding CD34 gate (right). Upper and lower rows represent cultures with and without MSC-conditioned medium. Red events, unstained controls; blue events, antibody-stained samples. Numbers denote percentages within the indicated gates relative to their respective parent populations. B. p53 and phospho-p53 levels [In Cell Western], γH2AX signal, intracellular 8-OHdG and 4-HNE, caspase-3 activity, and intracellular GSH and squalene in sorted CD34⁺/ABCG2⁺ cells, expressed as fold change relative to corresponding cisplatin-exposed cultures without MSC-conditioned medium. MSC-CM was associated with reduced 8-OHdG, 4-HNE, caspase-3 activity and p53 signals, and with increased intracellular GSH and squalene, whereas γH2AX remained modestly elevated. Data are mean ± [SEM] from n ≥ 3 independent experiments; *P < 0.05, ** p<0.01.

Because CM from cisplatin-exposed MSCs contained elevated squalene and GSH (Figure 4D), we investigated whether it could confer similar protection. Repeating the 2 µM cisplatin methylcellulose experiment with MSC-CM increased CFU-GEMM colony survival at four weeks (data not shown), extending the observations reported previously [(5)Figure 5]. Flow cytometry also identified a surviving CD34⁺/ABCG2⁺ population on day 7 BM-MNCs obtained from the methylcellulose media (data not shown). These findings raised two possibilities: this CD34+/ABCG2+ population could contribute directly to the persistent CFU-GEMM colonies or support the survival of neighboring colony-forming progenitors, as a form of altruism. We also proposed the hypothesis that p53-mediated stress response may be involved in cytoprotection (5).

These observations prompted us to return to the Boyden chamber system used to characterize the cisplatin-exposed HSC response in Figures 3 and 4. We asked whether HSCs in the lower compartment also contained a surviving CD34⁺/ABCG2⁺ population that could persist during extended culture and exhibit ASC-associated characteristics. We therefore used 4 µM cisplatin to match the exposure employed in the current co-culture system, rather than the 2 µM concentration used in the earlier four-week colony-survival experiments. Following the initial 72-h exposure, lower-compartment cells were cultured in methylcellulose containing re-added 4 uM cisplatin, supplemented with naïve MSC medium and a growth-factor cocktail lacking IL-3 and G-CSF. These cytokines were omitted with the aim of limiting differentiation and facilitating longitudinal characterization of the surviving CD34⁺/ABCG2⁺ population, rather than promoting conventional hematopoietic colony output. Cultures were maintained with or without CM from cisplatin-exposed MSCs characterized in Figure 4D, without MSCs in the upper compartment. This configuration allowed us to examine the persistence, phenotype and subsequent p53 response of the residual hematopoietic population and explore its potential relationship to ASC niche defense.

At day 7, cultures receiving MSC-CM showed a higher proportion of CD34 high cells than corresponding cultures. Analysis within the preceding CD34 gate identified an ABCG2 expressing population with lower phospho-p53 staining in the MSC-CM treated group (Figure 5A).

Our previous observation of reduced oxidative injury in ABCG2⁺ altruistic embryonic stem cells (1) prompted us to assess whether the surviving hematopoietic population exhibited a related response. We measured intracellular 8-OHdG and 4-HNE to assess oxidative DNA injury and lipid-peroxidation-associated injury, respectively, alongside GSH and squalene. γH2AX was measured to examine the accompanying DNA damage response.

Sorted CD34⁺/ABCG2⁺ cells receiving MSC-CM exhibited reduced p53 and phospho-p53 levels and lower caspase-3 activity relative to corresponding cisplatin-exposed cells maintained without CM. Intracellular 8-OHdG was approximately 3.4-fold lower, and 4-HNE was also reduced. In contrast, intracellular GSH and squalene increased approximately 4.6-fold and 6.8-fold, respectively, while γH2AX remained modestly elevated (Figure 5B). These findings associate MSC-CM treatment with reduced oxidative injury and apoptosis-associated activity despite persistence of a DNA-damage-associated signal.

### Surviving CD34⁺/ABCG2⁺ hematopoietic cells exhibit an early ASC-associated profile followed by increased p53 expression

We next followed the surviving CD34⁺/ABCG2⁺ population to determine whether its low-p53 phenotype persisted during extended culture with MSC-CM. The recovered population expanded approximately four- to fivefold over seven days and retained the ability to generate CFU-GM and CFU-GEMM in colony-forming assays (data not shown).

At day 10, flow cytometry continued to identify an ABCG2 expressing population with low phospho-p53 staining within the preceding CD34 gate (Figure 6A). The qPCR of the recovered CD34⁺/ABCG2⁺ population showed increased HIF2A, NANOG, SOX2, ABCG2, MDM2 and MYC expression, together with reduced CDKN1A/p21 expression. NFE2L2, encoding NRF2, was also elevated approximately 5.5-fold, alongside increased GCL expression (Figure 6B). Our previous characterization of EGFR-expressing TSD-associated altruistic CSCs (24) motivated examination of EGFR and the stress-survival-associated transcription factor SNAI2; both transcripts were elevated (Figure 6B), suggesting potentially shared features of adaptive altruism across these distinct populations. This transcriptional profile, together with low phospho-p53 staining, was consistent with an ASC associated adaptive response incorporating antioxidant-associated changes in the surviving hematopoietic population.

**Figure 6.**
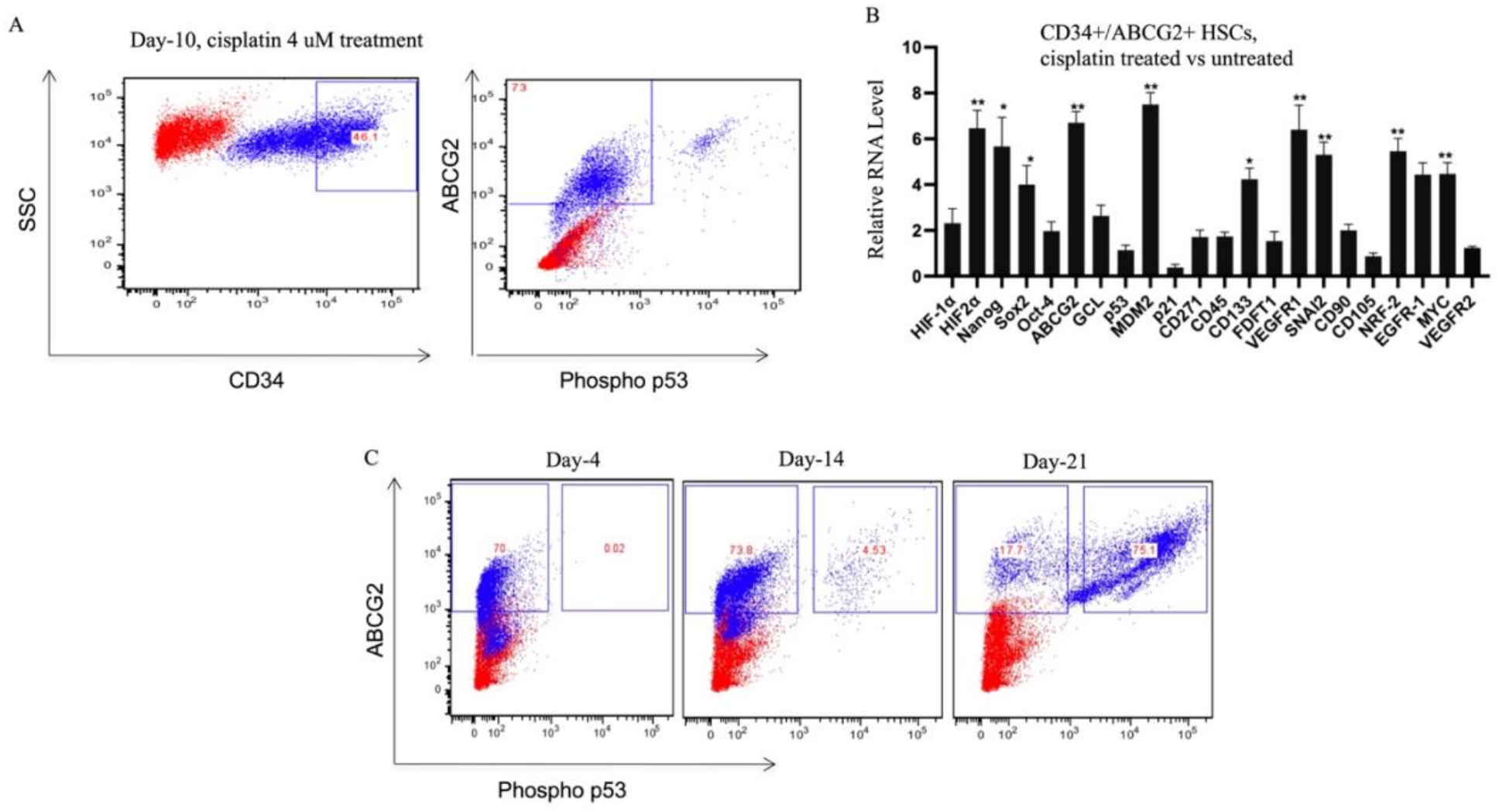
ASC-associated gene expression and time-dependent changes in phospho-p53 in surviving CD34⁺/ABCG2⁺ hematopoietic progenitors. The surviving population from the prolonged cisplatin-exposure assay (Figure 5) was followed during culture with conditioned medium from cisplatin-exposed MSCs (Figure 4D). **A.** Representative day-10 flow-cytometry plots showing CD34 expression versus side scatter (left), followed by ABCG2 and phospho-p53 staining within the preceding CD34 gate (right). **B.** Relative RNA expression in sorted CD34⁺/ABCG2⁺ cells by quantitative real-time PCR, shown as fold change relative to CD34+/ABCG2- cells. Stemness and ASC-associated transcripts (HIF2A, NANOG, SOX2, ABCG2, MDM2, MYC) were elevated and CDKN1A/p21 reduced, alongside induction of the antioxidant regulators NFE2L2 (∼5.5-fold) and GCL. EGFR and SNAI2 were included to test for overlap with the stress-adaptive programmed of the tumour stemness defense (TSD) phenotype; both were elevated. **C.** Representative flow-cytometry plots showing ABCG2 and phospho-p53 staining at days 4, 14 and 21 of the culture shown in A. The predominantly low-phospho-p53 population at the earlier time points shifted toward higher phospho-p53 staining by day 21. In A and C, red events represent unstained controls and blue events antibody-stained samples; numbers indicate percentages within the displayed gates relative to their respective parent populations. Data are mean ± [SEM] from n ≥ 3 independent experiments; *P < 0.05, **P < 0.01.

Longitudinal analysis showed predominantly low-phospho-p53 ABCG2 expressing cells at days 4 and 14, followed by a pronounced shift toward higher phospho-p53 staining at day 21 (Figure 6C). Together, these observations identify an early ASC-associated transcriptional profile and a low-phospho-p53 phenotype that was not sustained throughout extended culture.

While doing the circulating cancer cells, and circulating altruistic stem cell study in cancer patients (30), we recovered CD34+/ABCG2+ hematopoietic cells from n= 16 patients, and grew them in vitro in the naïve MSC media for two weeks. These hematopoietic cells showed rapid expansion, as well as ASC like activities (data not shown), indicating that the Altruistic hematopoietic stem cells may be identified in cancer patients. We found similar population of circulating altruistic hematopoietic stem cells in the slow responder cohorts of smear positive pulmonary tuberculosis patients (31).

### Squalene–whey supplementation supports clonogenic activity associated with MYC

The transient low-phospho-p53, ASC associated response observed in surviving CD34⁺/ABCG2⁺ HSCs cultured with squalene- and GSH enriched MSC-CM prompted us to investigate whether squalene-whey supplementation could support a similar response without MSC-CM. Cells were cultured in naïve MSC medium containing 25 µM squalene and 4 mg/mL undenatured whey protein (Immunocal), replacing BSA.

Undenatured whey protein (Immunocal) was selected because of its potential support to glutathione homeostasis through the provision of cysteine precursors. Our previous studies reported chemo preventive activity of undenatured whey protein in CD271^+^ oral mucosal cells and selective cytoprotective activity of whey protein isolated against chemotherapy-induced bone marrow progenitor toxicity (32, 33). To prepare the supplement, Immunocal was dissolved in water, gently warmed, and mixed with pre-homogenized squalene to form an emulsion, which was then added to the culture medium. Representative images showed extensive colony growth under the supplemented condition (Figure 7A). These observations, together with our earlier findings of squalene-associated hematopoietic growth and protection against platinum toxicity (5, 6), prompted further investigation of the underlying mechanism.

**Figure 7.**
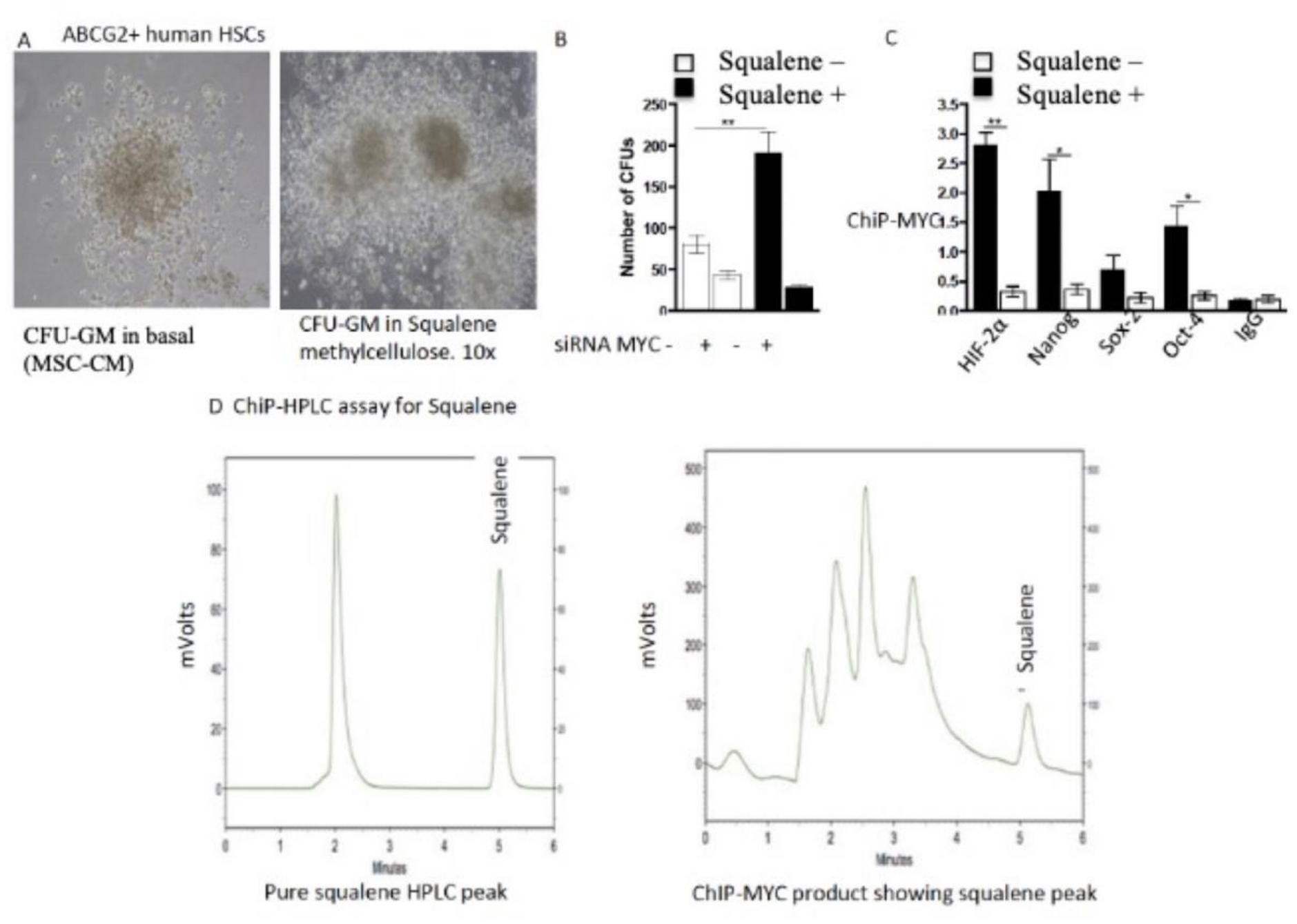
Squalene-associated clonogenic activity, MYC chromatin occupancy and recovery of a putative squalene peak from MYC-associated chromatin preparations. A. Representative phase-contrast images of CFU-GM colonies generated by ABCG2⁺ human hematopoietic cells under basal medium, MSC-conditioned medium and squalene-supplemented conditions. Squalene supplementation comprised 25 µM squalene with 4 mg/mL undenatured whey protein (Immunocal) replacing BSA in naïve MSC medium; the supplemented and basal arms therefore differ in both components. B. Colony formation with or without squalene supplementation and with MYC-targeting or non-targeting siRNA. MYC silencing markedly reduced colony formation under supplemented conditions. C. MYC chromatin immunoprecipitation followed by quantitative PCR assessing enrichment at HIF2A, NANOG, SOX2 and OCT4 regulatory regions in cultures with or without squalene, calculated by the percentage-input method against matched IgG and an off-target genomic region. Enrichment increased at HIF2A, NANOG and OCT4, with a smaller increase at SOX2. D. Representative HPLC chromatograms of the squalene standard (left) and the lipid extract of pooled anti-MYC chromatin immunoprecipitates (right), extracted by a modified Matyash method. In the standard trace, the early peak near 2 min is solvent and the later peak is squalene (retention time 5.1–5.2 min). The anti-MYC extract contained a peak eluting at [5.2] min, provisionally assigned as squalene; no corresponding peak was detectable in the matched IgG preparation (data not shown). Chromatograms are displayed on different vertical scales. Data in B and C are mean ± [SEM] from n ≥ 3 independent experiments; *P < 0.05, **P < 0.01.

We next investigated MYC as a potential contributor to squalene-associated protection and maintenance of the low-phospho-p53 state. This rationale drew on the evolutionary metabolic-adaptation framework proposed in *Science Behind Squalene* (4), which raised the possibility that ancient regulatory proteins such as MYC could functionally interact with isoprenoid metabolites, including squalene, during cellular adaptation. We considered whether such a relationship might contribute to the protective response observed here. Increased MYC and HIF2A transcript expression in the surviving CD34⁺/ABCG2⁺ population (Figure 6B) provided an experimental basis for examining MYC-dependent clonogenic activity and the possible association of squalene with MYC-containing chromatin complexes.

We first noted that siRNA-mediated MYC silencing markedly reduced the clonogenic response (Figure 7B). MYC silencing was also accompanied by increased apoptosis-associated activity and phospho-p53 levels (data not shown). These findings support a contribution of MYC to the survival and clonogenic activity observed under the supplemented culture conditions.

MYC chromatin immunoprecipitation followed by qPCR showed greater enrichment at the assayed HIF2A, NANOG and OCT4 regulatory regions in squalene-supplemented cultures. SOX2 showed a smaller increase (Figure 7C). These findings were consistent with increased MYC occupancy at selected stemness-associated loci.

To examine whether squalene was recovered with MYC-associated chromatin, anti-MYC immunoprecipitates underwent organic-phase lipid extraction using the Matyash method, followed by HPLC analysis. A peak corresponding to the squalene standard was detected in the anti-MYC preparation (Figure 7D), whereas no corresponding peak was detectable in the matched IgG control (data not shown). This differential recovery suggests an association of squalene with MYC-containing chromatin preparations, although direct binding and nonspecific carryover through other components of the preparation remain unresolved.

### Cytoprotection and DNA damage protection by CM of M-ASCs

To investigate whether the CM of altruistic BM-MSCs exert cytoprotection to HSCs, we performed the following experiments. Human bone marrow-derived Lin^−^/CD34^+^/CD38^−^/ CD90^+^ HSCs in the lower compartment were exposed to 4 µM cisplatin for 72 h in the absence (Cisplatin alone) or presence (+ASC-CM) of CM harvested from cisplatin-induced altruistic CD271⁺ BM-MSCs. Intracellular markers of genotoxic duress (*γ*H2AX) and heterochromatin maintenance (H3K9me3) were evaluated across independent biological replicates and plotted as fold change relative to untreated baseline controls. Exposure to cisplatin alone triggered severe double-strand break accumulation and DNA damage checkpoint activation, evidenced by an approximate 3.4-fold increase in *γ*H2AX levels alongside marked heterochromatin relaxation (H3K9me3 decreased to ∼0.4-fold of control). In sharp contrast, treatment with squalene- and GSH-enriched +ASC-CM significantly mitigated persistent DNA damage signaling (*γ*H2AX reduced to ∼1.4-fold, *P* < 0.05) and preserved/restored repressive heterochromatin architecture (H3K9me3 elevated to ∼1.8-fold, *P* < 0.05), reflecting the functional restoration of epigenetic stability and stem cell quiescence enclaves within the injured niche. Figure 8.

**Figure 8.**
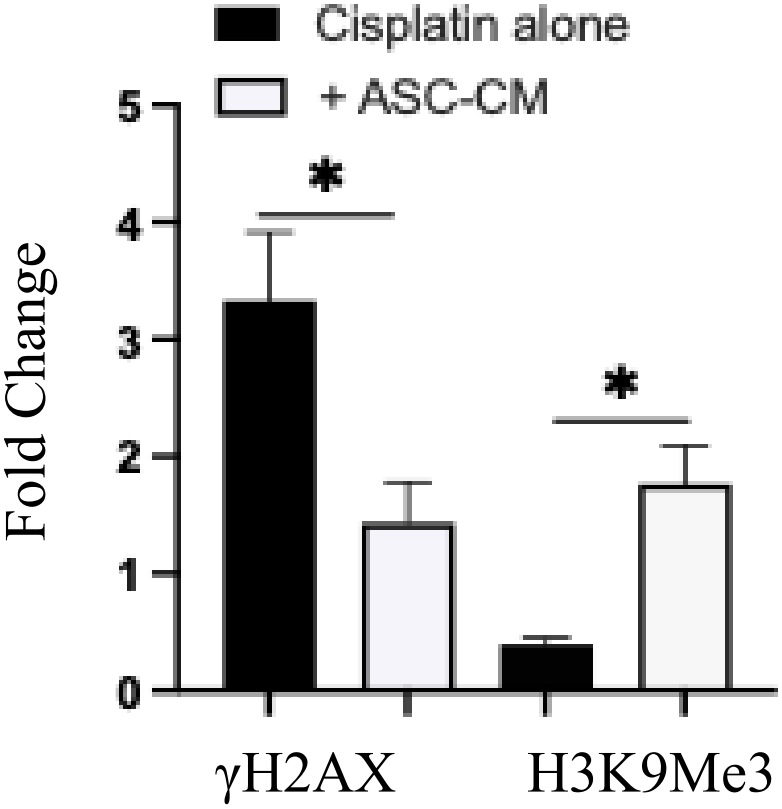
Conditioned medium from altruistic bone marrow mesenchymal stem cells (+ASC-CM) attenuates DNA damage signaling and restores repressive heterochromatin markers in cisplatin-injured hematopoietic progenitors. Human bone marrow-derived Lin⁻/CD34⁺/CD38⁻/CD90⁺ hematopoietic stem and progenitor cells (HSPCs) in the lower compartment were exposed to 4 µM cisplatin for 72 h in the absence (cisplatin alone) or presence (+ASC-CM) of conditioned medium from cisplatin-exposed CD271⁺ BM-MSCs characterized in Figure 4. γH2AX, a marker of DNA double-strand breaks, and the repressive histone mark H3K9me3 were measured by ELISA and plotted as fold change relative to untreated cells, which serve as the normalization reference (set to 1.0). Cisplatin alone increased γH2AX ∼3.4-fold and reduced H3K9me3 to ∼0.4-fold. Addition of squalene- and GSH-enriched ASC-CM limited the γH2AX increase to ∼1.4-fold and raised H3K9me3 to ∼1.8-fold, above the untreated reference. Data are mean ± SD from n ≥ 3 independent experiments; *P < 0.05 versus cisplatin alone (two-tailed Student’s t-test).

### Cisplatin injury increases bacterial recovery, which ASC-CM reverses while increasing the non-culturable fraction

As detailed in the Introduction, our previous work showed that severe respiratory viral infection triggers MSC altruism to rescue lung epithelial cells, while dormant *Mtb* exploits that transient growth surge to replicate and reactivate disease (2). In the malignant microenvironment, mycobacteria-infected CSCs instead undergo pyroptosis, releasing an HMGB1/p53 complex that drives bystander apoptosis of hypoxic stem cells (15), and oral pathogens synergize with cisplatin via TLR4 signaling to accelerate niche defense (16, 18).

These observations led us to ask how platinum damage alters the vulnerability of bone marrow cells to microbial invasion, and how the altruistic mesenchymal response shifts the balance between clearance and persistence. We reasoned that cisplatin inflicts membrane lipid peroxidation and genotoxic stress that promote bacterial entry, whereas ASC-CM enriched in squalene, reduced glutathione and trophic factors buffers recipient membranes against oxidative stress and limits internalization. We further reasoned that under deep niche hypoxia (1% O₂), where iNOS is not induced and nitrosating species are not formed, internalized bacilli would encounter an environment that quenches oxidative bursts without triggering lytic cell death, depriving them of replicative cues and favoring a non-replicating state.

To test this, lower-compartment cells were challenged with *Mtb* strain H37Rv or the anaerobic periodontal pathogen *F. nucleatum* following 72 h of cisplatin exposure (day 0 of infection) under 1% O₂. After two weeks of culture, cells were lysed and evaluated for bacterial burden and capturability.

In the cisplatin-alone group, lacking upper-compartment BM-MSC support, cells showed marked susceptibility to acute infection: *Mtb* burden increased approximately 2.5-fold and culturable *F. nucleatum* recovery ∼6.9-fold relative to baseline, while the non-culturable fractions of both organisms remained near baseline. Treatment with ASC-CM attenuated bacterial recovery (<0.5-fold for *Mtb*, ∼0.7-fold for *F. nucleatum*) and increased the *Mtb* VBNC fraction ∼2.4-fold and the *F. nucleatum* 16S rRNA signal ∼7.2-fold (Figure 9).

**Figure 9.**
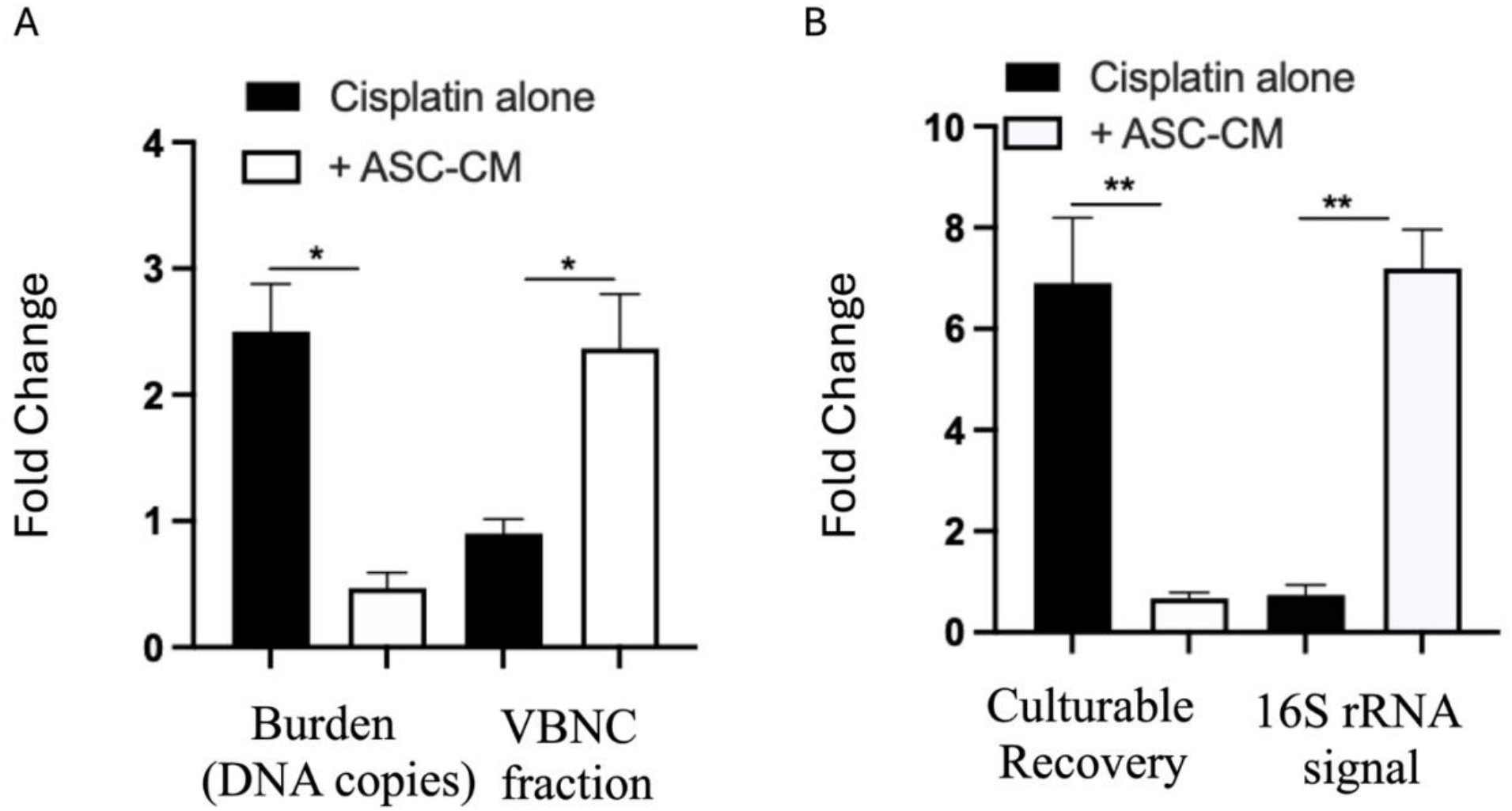
ASC-CM reduces culturable bacterial recovery and increases the non-culturable fraction following cisplatin injury. Lower-compartment bone marrow cells were exposed to 4 µM cisplatin for 72 h (day 0 of infection) under serum-free hypoxia (1% O₂), then challenged with Mycobacterium tuberculosis H37Rv (MOI 5:1) or Fusobacterium nucleatum (MOI 50:1) with or without ASC-CM from cisplatin-exposed CD271⁺ BM-MSCs (Figure 4), and cultured for 2 weeks under 1% O₂. **A.** Mtb burden (bacillary DNA copy number) and VBNC fraction (resuscitated minus spontaneous CFU), as fold change in cisplatin-alone versus +ASC-CM cultures. **B.** Culturable F. nucleatum recovery (anaerobic culture) and 16S rRNA signal (RT-qPCR, normalized to host GAPDH), as fold change between the same conditions. Assays are detailed in Methods. Data are mean ± SEM from n = 3 independent biological experiments; *P < 0.05, **P < 0.01 (two-tailed Student’s t-test).

For *Mtb*, extracellular bacilli were cleared with amikacin on day 2, and 70% of viable bacilli were non-culturable on direct plating but were recovered after pre-incubation in 7H9 containing 50% ESPSN, a source of resuscitation-promoting factors. The non-replicating population was therefore predominantly in a VBNC state.

The *F. nucleatum* arm supports persistence but not dormancy. No bactericidal step was used to clear extracellular bacteria, so recovered organisms may include surface associated as well as intracellular bacteria; no resuscitation assay was performed; and 16S rRNA normalized to host *GAPDH* reports bacterial load per host cell rather than physiological state. We therefore describe these organisms as persistent and non-culturable, and a VBNC phenotype for *F. nucleatum* remains to be established.

### Characterizing ASC Defense Activation by Environmental Toxicants in the BM-MSC–HSC Platform

Environmental toxicants may affect both hematopoietic cells and their supporting stromal niche. We investigated whether a two-stage screening approach could identify toxicant exposures associated with ASC defense responses in a bone-marrow model. Environmental toxicants were initially screened using hematopoietic colony inhibition following in vitro culture of BM-MNCs in methylcellulose media for 2 and 4 weeks as described previously (5).

The combined screening criterion comprised approximately 50% reduction in colony formation relative to matched controls and more than 25% loss of CFU-GEMM colonies following 4 weeks of culture (5) with several toxicants at different concentrations as mentioned in the method section (Figure 10, A-B). In contrast to the suppressive effects of these xenobiotics, the phorbol ester 12-O-tetradecanoylphorbol-13-acetate (TPA, 0.1 µM) stimulated early colony blast expansion at day 14 and sustained high colony counts at day 28 (Figure 10 A,B).

**Figure 10.**
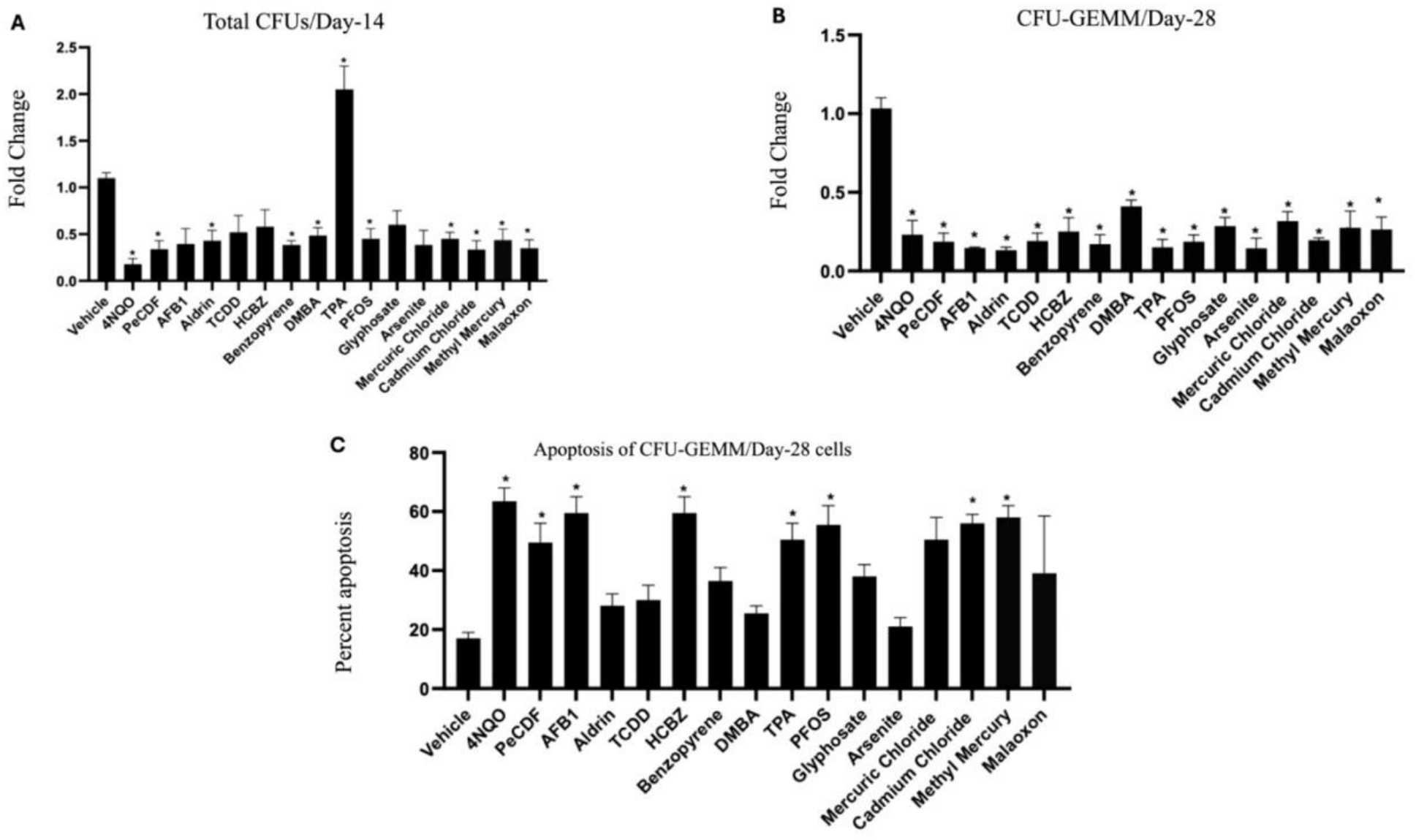
Environmental toxicant screening in single-compartment methylcellulose cultures identifies selective apoptosis reduction in 4-week CFU-GEMM colonies. Primary human bone marrow mononuclear cells (BM-MNCs) were cultured in single-compartment methylcellulose under physiological hypoxia (1% O₂) with the indicated toxicants, at the concentrations given in Methods, pre-titrated to deliver approximately equitoxic colony suppression. A. Day-14 total colony output (CFU-GM and CFU-GEMM), as fold change relative to vehicle control. B. Day-28 persistent CFU-GEMM survival after 4 weeks of continuous culture (5), as fold change relative to vehicle control. C. Apoptosis in 4-week CFU-GEMM colonies, isolated, dissociated and scored by TUNEL, as percentage of TUNEL-positive cells. Data are mean ± SEM from n ≥ 3 independent biological replicates; *P < 0.05 versus vehicle control (one-way ANOVA with Dunnett’s multiple comparison test).

Previously, we showed that 50% of the CFU-GEMM cells underwent apoptosis following 2 µM Cisplatin treatment (5). Here, evaluation of 4-week CFU-GEMM colonies revealed elevated apoptotic death (∼50%–63% TUNEL-positive cells) across most screened toxicant exposures, including 4-NQO, PeCDF, AFB1, HCBZ, PFOS, mercuric chloride, and cadmium chloride (Figure 10 C). Remarkably, six environmental toxicants-aldrin, 2,3,7,8-TCDD, benzo[a]pyrene, DMBA, glyphosate, and sodium arsenite markedly suppressed apoptotic cell death, maintaining apoptotic frequencies between 20% and 38% (Figure 10 C). Among these, sodium arsenite (∼21%), DMBA (∼25%), aldrin (∼28%), and TCDD (∼30%) maintained apoptosis levels statistically indistinguishable from untreated vehicle controls (∼17%) (Figure 10 C). This apparent cytoprotection was unexpected because these same six compounds produced pronounced reductions in persistent CFU-GEMM colony counts (Figure 10 B), confirming substantive toxicity toward primary hematopoietic progenitor pools.

Following the toxicant-screening results in Figure 10, we investigated whether BM-MSC support could reduce the hematopoietic injury observed during toxicant cisplatin co-exposure. In the single-compartment methylcellulose assay, based on our previously described approach (5), selected toxicants increased cisplatin-associated apoptosis in cells recovered from day-28 CFU-GEMM colonies (Figure 11 A).

**Figure 11.**
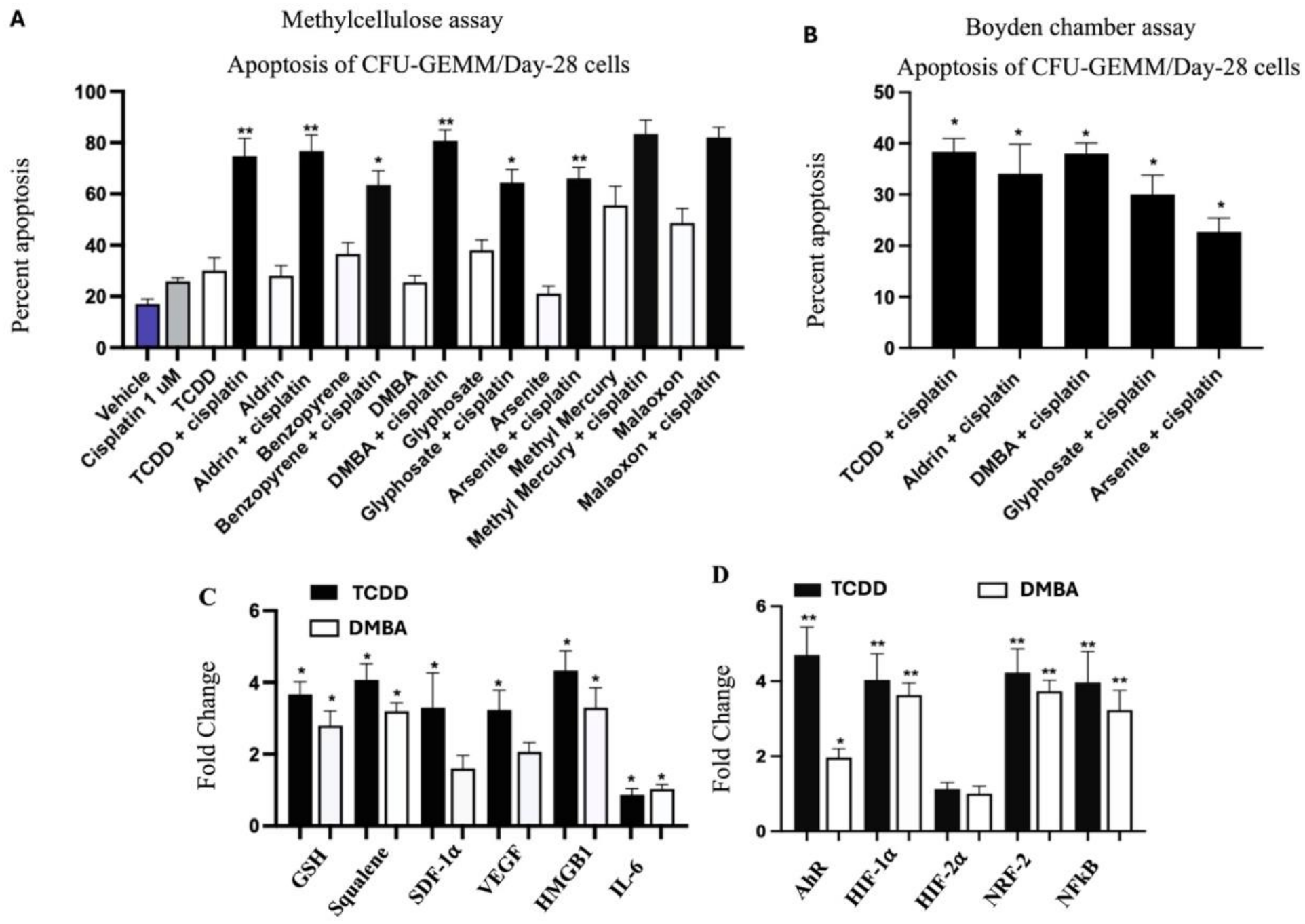
MSC-mediated protection against toxicant–cisplatin injury and the stromal AhR response. **A.** Apoptosis in cells recovered from day-28 CFU-GEMM colonies after co-exposure to cisplatin and the indicated toxicants in single-compartment methylcellulose (5), scored by TUNEL. **B.** Matched co-exposures in the two-compartment Boyden chamber, with hematopoietic cells in the lower compartment and CD271⁺ BM-MSC spheroids in the upper insert. Apoptotic frequencies in lower-compartment cells were lower than in the corresponding single-compartment cultures: ∼75% to ∼38% for TCDD, ∼77% to ∼34% for aldrin, ∼80% to ∼38% for DMBA, ∼66% to ∼30% for glyphosate and ∼66% to ∼23% for sodium arsenite. **C, D.** To test whether toxicant exposure alone is sufficient to induce the stromal response, upper-compartment CD271⁺ BM-MSC spheroids were exposed to TCDD (0.1 µM) or DMBA (1 µM) without cisplatin. Values are fold change relative to vehicle-treated MSCs. **C.** Day-7 secretome. Extracellular reduced glutathione (GSH) rose ∼3.7-fold and ∼2.8-fold and squalene ∼4.0-fold and ∼3.2-fold, with significant increases in SDF-1α (CXCL12), VEGF and HMGB1. IL-6 remained at or below the vehicle-control level (∼0.85-fold and ∼1.0-fold). **D.** qPCR of CD271⁺/ABCG2⁺ BM-MSCs after 72 h. AHR increased ∼4.7-fold and ∼2.0-fold, HIF1A ∼4.0-fold and ∼3.6-fold, NFE2L2 (encoding NRF2) ∼4.2-fold and ∼3.7-fold, and RELA ∼4.0-fold and ∼3.2-fold, while EPAS1 (HIF2A) remained near baseline (∼1.1-fold and ∼1.0-fold). Data are mean ± SEM from n ≥ 3 independent biological replicates; *P < 0.05, **P < 0.01 versus vehicle control (two-tailed Student’s t*-test or one-way ANOVA with Dunnett’s test)*.

We next evaluated corresponding combined exposures in the two-compartment Boyden chamber platform, with hematopoietic cells in the lower compartment and BM-MSCs in the upper insert. Compared with the single-compartment cultures, MSC-supported cultures exhibited lower apoptotic frequencies following co-exposure to cisplatin and TCDD, aldrin, DMBA, glyphosate or sodium arsenite (Figure 11 B). Approximate apoptotic frequencies decreased from 75% to 38% for TCDD, 77% to 34% for aldrin, 80% to 38% for DMBA, 66% to 30% for glyphosate and 66% to 23% for sodium arsenite. Conditioned medium from upper-compartment BM-MSCs in the cisplatin plus toxicant co-exposures showed increased GSH, squalene, VEGF and SDF-1α (data not shown), indicating that the protection in Figure 11B was accompanied by a cytoprotective secretory response.

To test whether toxicant exposure alone is sufficient to induce the stromal response, upper-compartment CD271⁺ BM-MSC spheroids were exposed to TCDD or DMBA without cisplatin. Both increased extracellular GSH, approximately 3.7-fold and 2.8-fold, and squalene, approximately 4.0-fold and 3.2-fold, relative to vehicle-treated MSCs. SDF-1α/CXCL12, VEGF and HMGB1 also increased, whereas IL-6 remained at or below the vehicle-control level (∼0.85-fold and ∼1.0-fold; Figure 11C). Toxicant exposure alone was therefore sufficient to induce selective changes in antioxidant and niche-associated extracellular factors, identifying a candidate basis for the protection in Figure 11B, which was measured under cisplatin co-exposure. qPCR of upper-compartment CD271⁺/ABCG2⁺ BM-MSCs showed increased AHR (∼4.7-fold and ∼2.0-fold), HIF1A (∼4.0-fold and ∼3.6-fold), NFE2L2 (∼4.2-fold and ∼3.7-fold) and RELA (∼4.0-fold and ∼3.2-fold), while EPAS1, encoding HIF-2α, remained near baseline (∼1.1-fold and ∼1.0-fold; Figure 11D). These findings identify a stress-associated transcriptional profile accompanying the secretory response.

Because AHR induction in BM-MSCs accompanied a protective phenotype, we asked whether the same receptor is engaged in malignant cells under comparable exposures. We previously identified an ABCG2⁺ tumor stemness phenotype in MCF-7 breast cancer cells following hypoxia/oxidative stress, in which HIF-2α-dependent self-renewal was accompanied by high AHR expression (21). Extending this to environmental exposures, selected toxicants reduced cisplatin sensitivity in MCF-7 cells, and this resistance was attenuated by AHR inhibition (data not shown).

Together, these experiments show that MSC support reduces hematopoietic apoptosis during toxicant–cisplatin co-exposure, and that toxicant exposure alone induces a cytoprotective secretome in BM-MSCs. Notably, this response involved HIF1A, NRF-2 and NFkB without induction of EPAS1, distinguishing it from the HIF-2α-associated ASC profile observed after cisplatin exposure (Figure 4C). The results support a soluble-factor-mediated contribution to niche defense in the Boyden chamber assay.

## Discussion

This study traces the evolution of a BM-MNC cisplatin-toxicity model into a compartment-resolved assay for investigating stem cell altruism. Each developmental step addressed a specific question: whether marrow-derived MSC and HSC populations exert altruistic cytoprotection, whether purified MSCs reproduce that activity, whether a defined mesenchymal–hematopoietic culture maintains relevant stemness, and whether protective function can be linked to the response and subsequent fate of individual populations. Selected hematopoietic recovery findings were presented in our accompanying study of clinical-grade MSC function (Sandhya et al., 2026; Figure 8A–B).

The present work provides the assay’s developmental context and additional characterization of responding MSCs (Figures 1–4), surviving CD34⁺/ABCG2⁺ hematopoietic cells (Figures 5–6), squalene-associated clonogenic activity involving MYC (Figure 7), and activation of niche defense by pathogens and environmental toxicants.

Our earlier methylcellulose model established cisplatin-induced hematopoietic injury and selective protection by exogenous squalene (5). Mixed BM-MNC experiments subsequently revealed stromal outgrowth, retained colony-forming activity and transferable conditioned-medium protection, indicating that marrow-derived cells generate an endogenous protective response, though heterogeneous cultures could not identify the contributing populations. Purified adherent MSCs survived cisplatin exposure but did not sustain naïve stemness characteristics, significantly upregulate the ASC-associated genes examined, or produce significantly protective conditioned medium. Preserved MSC viability alone therefore did not reproduce the activity seen in mixed cultures.

This motivated reconstitution of a defined population comprising 60% CD133⁺/CD271⁺/CD45⁻ MSCs and 40% CD133⁺ hematopoietic cells, informed by evidence that soluble-factor crosstalk supports mesenchymal and hematopoietic progenitor maintenance (10, 13, 14). Retention of stromal clonogenicity, multilineage colony-forming activity and LTC-IC activity provided functional evidence of population maintenance, while remaining distinct from demonstration of long-term repopulating HSC function. Sorting for CD133⁺/CD271⁺ captures the most primitive perivascular naïve MSC fraction, which supports hematopoiesis and can act as a sanctuary niche during pathogen dormancy (7, 13). However, this culture system did not resolve stromal from hematopoietic responses during injury, so we adapted the Boyden chamber configuration previously used to isolate CSCs (34).

The platform distinguishes recovery after acute injury from adaptation during continued exposure: the exposure–washout arm examines hematopoietic recovery after a 72-hour cisplatin challenge, whereas the prolonged-exposure arm examines survival when cisplatin is re-added to the lower compartment. Because exposure duration and cytokine composition influence the populations recovered, these configurations address complementary questions and are not equivalent measures of toxicity. Physical separation permits independent analysis of each compartment while maintaining soluble-factor exchange, helping distinguish intrinsic resistance from protection conferred by supporting cells; CM transfer tests whether that protection can be conveyed without continued MSC co-culture; and longitudinal sampling connects early expansion, transcriptional change and secretion with subsequent apoptosis or senescence in the responding population.

Evidence for MSC altruism emerges from coordinated functional, molecular and temporal responses. MSC-supported cultures showed improved hematopoietic recovery, and conditioned-medium transfer demonstrated transferable protective activity. These effects accompanied transient expansion of CD271⁺/ABCG2⁺/CD45⁻ MSCs, increased ASC associated gene expression, and elevated extracellular GSH, squalene and selected growth factors. Examining these endpoints together is more informative than assigning an altruistic phenotype from markers alone. Early expansion and secretion were followed by apoptosis in floating cells collected during days 19–21 and senescence-associated changes in residual adherent cells, supporting a temporally limited response, though not establishing that providing protection caused the subsequent apoptosis or senescence.

The p53 findings connect this response with our earlier characterization of altruistic human embryonic stem cells, in which initial p53-MDM2 oscillations gave way to a sustained high-MDM2/low-p53 state lasting approximately two weeks, associated with enhanced stemness and cytoprotective activity and disrupted by HIF-2α inhibition (1). Here, a low phospho-p53 state was associated with the primitive compartment in three independent settings-Lin⁻/CD133⁺ BM-MNC-derived cells, CD271⁺/ABCG2⁺ MSCs and CD34⁺/ABCG2⁺ HSCs; suggesting that p53 suppression is a property of the responding stem cell fraction rather than of any single stressor. In the surviving CD34⁺ HSCs population, this state was transient, exhibiting ASC-associated features, including reduced Ser15 phosphorylation relative to populations lacking those features. The low p53 phospho cells showed subsequent increase in p53-associated responses. This pattern corresponds to the Adaptive Altruism framework, in which a reversible low-p53 state underlies transient cytoprotective capacity that is subsequently relinquished (3); the present data provide a physiological counterpart in non-malignant bone marrow to the tumor-associated form described there. Importantly, these results provided rationale for us to study the p53/MDM2 oscillation in these cells, as well as Lin-/CD133+ cells, which is beyond the scope of this pre-print. Testing whether oscillations are altered requires kinetic measurement of both p53 and MDM2, and reduced phospho-p53 should be interpreted alongside total p53.

The hematopoietic experiments addressed an unresolved observation from our 2003 study: viable cells persisted within four-week CFU-GEMM colonies despite prolonged cisplatin exposure. MSC-conditioned medium was associated with a higher proportion of CD34-high cells and reduced phospho-p53 staining within the CD34-gated, ABCG2-expressing population, with a later shift toward higher phospho-p53 indicating the state was not maintained indefinitely. These cells could contribute directly to colony formation, support neighboring progenitors, or both; their ASC associated phenotype identifies a candidate altruistic population but demonstrating that they protect neighboring cells remains necessary.

During our studies of circulating cancer cells and ASC-associated populations in cancer patients (30), we also recovered circulating CD34⁺/ABCG2⁺ hematopoietic cells from 16 patients. When maintained in naïve MSC medium for two weeks, these cells exhibited rapid expansion and ASC-like activities (data not shown). A phenotypically similar circulating population was observed in slow responders within our smear-positive pulmonary tuberculosis cohorts (31). These preliminary observations raise the possibility that stress-adapted, ASC-associated hematopoietic populations occur in patients with cancer and persistent infection, providing a clinical rationale for their characterization using the niche-defense assay. Their identification as functionally altruistic cells will require linking their phenotype to protection of neighboring cells and documenting their subsequent fate.

Maintenance of primitive hematopoietic activity in vitro depends on both medium composition and the supporting cellular environment. Petzer and colleagues demonstrated expansion of human long-term culture-initiating cells in defined serum-free medium, establishing that culture conditions can support amplification of primitive hematopoietic activity (35). Earlier limiting-dilution studies established a functional approach for measuring sustained hematopoietic progenitor production on supportive marrow stromal layers (36). Subsequent three-dimensional hydrogel–MSC cultures reproduced selected features of the marrow niche, supporting a quiescent primitive hematopoietic population alongside multilineage hematopoiesis (37). More recently, co-culture with MSC spheres under hypoxia increased CD34⁺/CD38⁻ cell yields, colony-forming and LTC-IC activity, and expression of self-renewal- and homing-associated markers (38). These findings support evaluating culture architecture and oxygen conditions together with functional hematopoietic endpoints (35). Non-contact suspension studies also demonstrated expansion of mesenchymal progenitors while retaining a CD45⁻/CD49e-low phenotype that changed following adherent culture (39), reinforcing the importance of characterizing the supporting stromal population. Conventional MSC criteria emphasize plastic adherence, characteristic surface-marker expression and trilineage differentiation (40); maintenance of the naïve CD271⁺ population examined here therefore requires additional phenotypic and functional characterization, as described in our previous studies (13, 14). Our platform builds on these approaches by linking hematopoietic maintenance and recovery after injury with the secretory response and subsequent fate of the supporting MSCs. Recipient-cell EGFR expression provides a further mechanistic lead: Fang and colleagues demonstrated that EGFR-dependent activation of DNA-PKcs supports DNA repair and hematopoietic regeneration after irradiation in murine and human systems (41). This provides a rationale for investigating EGFR-associated repair in our cisplatin model, without establishing that the same mechanism accounts for the protection observed here.

Squalene is a candidate mediator of the antioxidant-associated hematopoietic protection observed here. In cholesterol-auxotrophic ALK⁺ anaplastic large cell lymphoma, squalene accumulation protects cells against ferroptotic death, demonstrating that its protective effects can also benefit malignant cells (42). Hypoxia additionally regulates squalene metabolism through altered processing of squalene monooxygenase, linking oxygen availability with the handling of this metabolite (43). Our previous work on locally prepared whey protein isolates reported selective cytoprotective activity against chemotherapy-associated bone marrow injury (32), providing a complementary rationale for examining squalene–whey supplementation. Together with the increased extracellular squalene and transferable MSC-conditioned-medium protection demonstrated in the present study, these observations support investigation of squalene in altruistic niche defense. Our accompanying computational study identifies a predicted squalene–KEAP1 interaction as a potential mechanistic lead (44), although its contribution to hematopoietic protection requires experimental validation.

The recipient-cell measurements connect this candidate extracellular protection with antioxidant-associated changes in the surviving hematopoietic population. Increased intracellular GSH and squalene accompanied reduced 8-OHdG, 4-HNE and caspase-3 activity, whereas γH2AX remained elevated, supporting attenuation of oxidative injury without complete resolution of the DNA-damage response. Higher antioxidant levels could reflect uptake, altered synthesis or metabolism, or enrichment of a surviving subpopulation. These findings extend our earlier studies of exogenous squalene-mediated protection against platinum injury toward investigation of MSC-derived protective activity (5, 34). Increased NFE2L2 and GCL expression adds an antioxidant-associated transcriptional component and provides a rationale for examining the predicted squalene-KEAP1 interaction described in our accompanying computational study(44), without validating it; NRF2 stabilization and activity remain distinct from NFE2L2 transcript abundance. Additional survival pathways provide complementary context: SNAI2 limits p53-mediated apoptosis through PUMA repression, HIF-2α protects hematopoietic progenitors from stress-associated apoptosis, and EGF–EGFR signaling supports hematopoietic regeneration (41, 45–47). Their expression in the surviving population identifies candidate mechanisms for functional investigation. EGFR expression also provides a point of comparison with the TSD-associated cancer stem cell population described previously (24).

The squalene–whey supplementation experiments on CD34+/ABCG2+ hematopoietic progenitor provided a complementary approach to examining the role of MYC in clonogenic adaptation during stress. MYC silencing reduced clonogenic activity, supporting its involvement in the clonogenic response under these conditions and suggesting a potential role in stem cell niche defense. Chromatin immunoprecipitation followed by qPCR (ChIP–qPCR) showed increased MYC occupancy at selected stemness-associated regulatory regions, linking this functional response with MYC engagement at relevant loci. Recovery of a chromatographic signal corresponding to squalene from anti-MYC chromatin preparations, absent in matched IgG, suggests preferential association with MYC containing material but does not identify the interacting component or establish direct binding; orthogonal chemical identification and additional recovery controls are required.

The transient nature of the ASC-associated response also raises questions about its relationship to hematopoietic aging. Our preliminary findings on chemotherapy-induced accelerated aging and ASC-associated protection provide a basis for investigating this relationship (48). In the present study, early protective responses preceded late apoptosis- and senescence-associated changes in MSCs. Longitudinal studies could therefore examine whether the capacity to initiate and resolve niche defense changes with age or repeated chemotherapy exposure, and whether this capacity predicts hematopoietic recovery.

Together these findings extend the framework proposed in *The Science Behind Squalene* (4) into experimentally accessible questions. The platform’s contribution does not depend on establishing a single continuous squalene-MYC-NRF2 pathway but provides a functional framework for determining how candidate mechanisms contribute to the initiation, maintenance and resolution of bone marrow stem cell altruism. Future work could examine how niche-defense responses influence hematopoietic quiescence, regenerative capacity and aging (49) and whether late apoptosis and senescence in responding MSCs limit their capacity to support successive rounds of injury and recovery.

### Pathogen challenges extend the assay to microbial association and persistence

The pathogen experiments extend the assay from protection against chemical injury to how a protective niche environment influences microbial persistence. This builds on our identification of CD271⁺ BM-MSCs as a niche for dormant *Mtb* and evidence of *Mtb* persistence within the hypoxic MSC compartment after treatment (7, 13) , and on related work identifying CD271⁺ MSCs as a possible niche for *Leishmania infantum* (Lopes et al., 2016). Pathogen-associated stress also modifies protective populations themselves: in a coronavirus injury model, MSC altruistic responses accompanied epithelial protection while dormant Mtb within responding MSCs reactivated (2), whereas in malignant niches mycobacterial infection elicited cancer stem cell pyroptosis and extracellular HMGB1/p53-associated activity (15). Host protection, microbial persistence and pathogen-associated cell death therefore stand in different relationships depending on cell population and stress context, which argues for measuring host and microbial outcomes together rather than if improved host survival promotes clearance.

Our review of oral microbiota and cancer stemness extended this framework to microbial signals, inflammation and oxidative stress (18), and experimental work showed that conditioned medium from LPS-exposed ABCG2⁺ cancer stem cells increased MSC secretion of SDF-1α, VEGF and GSH, alongside TLR4 sensitive stemness responses to *F. nucleatum* from patient saliva(17). Co-exposure of SAS cells to cisplatin and patient-derived *F. nucleatum* or *P. gingivalis* subsequently produced a TSD-like phenotype with increased HIF-2α, ABCG2 and MYC expression, attenuated by TLR4 inhibition (17). These provide a malignant-cell counterpart to the present marrow experiments.

Here, cisplatin-exposed cultures showed increased microbial recovery, while ASC-CM reduced recovery and increased the non-culturable fraction. For Mtb, recovery following ESPSN resuscitation supports a viable but non-culturable population, although interpreting this requires distinguishing total burden from the proportion requiring resuscitation. For *F. nucleatum*, extracellular bacteria were not eliminated before lysis, so recovered organisms may include surface-associated bacteria, and persistent 16S rRNA does not independently establish viability, non-replication or a VBNC state; these findings therefore support further investigation without establishing an intracellular HSC reservoir. A niche response that preserves host progenitors may simultaneously alter conditions governing microbial survival or reactivation (2, 7, 13), and the platform permits testing whether host protection and microbial persistence depend on shared or distinct extracellular factors.

### Environmental toxicants reveal context-dependent niche defense

The toxicant experiments extend the assay beyond a single chemotherapy injury. TCDD, DMBA, benzo[a]pyrene, aldrin, glyphosate and sodium arsenite reduced colony formation, yet cells recovered from surviving four-week CFU-GEMM colonies showed comparatively low apoptotic frequencies, indicating that colony inhibition and the phenotype of surviving cells capture different aspects of injury. This may reflect stress adaptation, selection of resistant cells, or contributions from protective neighboring populations; its resemblance to the reduced apoptosis seen with squalene supplementation in our earlier cisplatin experiments motivated investigation of niche-associated protection (5).

Selected toxicant-cisplatin combinations increased apoptosis in cells recovered from CFU-GEMM colonies in single-compartment cultures, whereas Boyden cultures with BM-MSCs in the upper compartment showed lower apoptotic frequencies: approximately 75% to 38% for TCDD, 77% to 34% for aldrin, 80% to 38% for DMBA, 66% to 30% for glyphosate and 66% to 23% for sodium arsenite. The platform thus permits direct toxicity, chemotherapy potentiation and MSC-associated protection to be examined as distinct outcomes.

AHR is a plausible link between environmental sensing and the stromal response. Functional AHR and its partner ARNT are present in murine bone marrow stromal cells (50), and AHR agonists can suppress stromal IL-6 (51), supporting a view of marrow stroma as an active participant in toxicant responses rather than a passive injured bystander. In BM-MSCs exposed to TCDD or DMBA alone, AHR, HIF1A, NFE2L2 and RELA increased relative to vehicle-treated controls while EPAS1 remained near baseline, a profile distinct from the HIF-2α-associated ASC response seen after cisplatin exposure and from the high-HIF-2α state that characterizes Adaptive Altruism in tumor settings suggesting that different stressors may converge on a similar secretome through different transcriptional routes. AHR crosstalk with hypoxic, inflammatory and antioxidant pathways provide a framework for interpreting this (52), but parallel transcript increases identify candidate interactions rather than a signaling sequence: increased AHR abundance does not demonstrate ligand-dependent activation, nor do NFE2L2 or RELA transcripts establish NRF2 or NF-κB activity.

The secretory measurements provide functional context. CM from toxicant-exposed upper-compartment MSCs showed approximately 2.8 to 3.7-fold increases in extracellular GSH and 3.2- to 4.0-fold increases in squalene, with increases in SDF-1α/CXCL12, VEGF and HMGB1, connecting these experiments to our earlier demonstrations of squalene-mediated protection against platinum injury (5, 6). The protective activity of the complete secretome cannot be assigned exclusively to squalene or GSH; establishing the respective roles will require functional perturbation within the compartment-resolved assay. IL-6 remained near the reference level. While relevant to the observation that AHR agonists can alter stromal IL-6 (51), this does not by itself demonstrate active suppression in our cultures; it indicates a selective rather than uniform secretory response and raises the question of how cytokine composition influences progenitor maintenance in a system that omits exogenous IL-6 and IL-3.

In contrast, selected toxicants reduced cisplatin sensitivity in MCF-7 breast cancer cells, with AHR inhibition attenuating this resistance, raising the possibility that features beneficial to normal niche defense may be recruited during malignant stress adaptation. We previously found that MCF-7 cells subjected to hypoxia/oxidative stress acquire an ABCG2⁺ tumour stemness phenotype with HIF-2α-dependent self-renewal, TLR-2/NF-κB activation downstream of HMGB1, and high AhR expression (21). Extending this to environmental exposures, selected toxicants reduced cisplatin sensitivity in these cells, and AHR inhibition attenuated that resistance. This raises the possibility that features beneficial to normal niche defense are recruited during malignant stress adaptation, and warrants investigation of whether cancer cells hijack toxicant-associated cytoprotection as a form of Adaptive Altruism (3). We are also studying whether toxicant and pathogen induced stem cell altruism could be involved in oncogenesis (33).

In summary, this study traces the evolution of our 2003 BM-MNC cisplatin toxicity model into a stem cell niche defense assay for investigating bone marrow stem cell altruism. The platform links hematopoietic protection with the molecular and secretory responses and subsequent fate of supporting MSCs, while permitting separate characterization of recipient-cell adaptation. Transient ASC-associated responses, including a low-p53 state and antioxidant-rich conditioned medium, provide experimentally accessible features for investigating protective function and its temporal regulation. Applications involving environmental toxicants and pathogens extend the assay to combined injury and microbial persistence, while its use in clinical-grade MSC characterization demonstrates translational relevance.

## Data Availability Statement

The data supporting the findings of this study are available from the corresponding author upon reasonable request.

## Author contributions

LP: Data curation, Formal analysis, Investigation, Methodology, Writing – original draft, Writing – review & editing. PJS: Investigation, Methodology, Writing – review & editing. BP: Investigation, Methodology, Writing – review & editing. PD: Formal analysis, Investigation, Methodology, Writing – review & editing. US: NRD: Formal analysis, Investigation, Methodology, Writing – review & editing. Investigation, Resources, Writing – review & editing. RBM: Methodology, Writing – review & editing. RT: Methodology, Writing – review & editing. HY: Methodology, Supervision, Writing – review & editing. BD: Conceptualization, Data curation, Formal analysis, Funding acquisition, Investigation, Methodology, Project administration, Resources, Supervision, Validation, Visualization, Writing – original draft, Writing – review & editing.

## Acknowledgements

The authors sincerely extend their gratitude to the members of the Department of Cancer and Stem Cell Biology, KaviKrishna Laboratory (Autonomous), Research Park, Indian Institute of Technology Guwahati, Guwahati, Assam, India; the Department of Experimental Therapeutics and the Department of Global Health and Social Medicine, Thoreau Laboratory for Global Health, M2D2, University of Massachusetts Lowell, Massachusetts, USA; the Department of Biomedical and Nutritional Sciences, Zuckerberg College of Health Sciences, University of Massachusetts Lowell, Massachusetts, USA; the Division of Pediatric Laboratory Medicine, The Hospital for Sick Children (SickKids), Toronto, Ontario, Canada; and The Forsyth Institute, Cambridge, Massachusetts, USA, for their valuable scientific insights, technical expertise, institutional support, and contributions to the completion of this research. The authors are particularly grateful to Dr. Melvin H. Freedman and the members of his laboratory, Division of Haematology/Oncology, The Hospital for Sick Children, Toronto, and to Dr. Gideon Koren and Dr. Sylvain Baruchel, for their guidance and support during the early phase of this work. The authors also thank Dr. Aru Narendran and Mrs. Wilma Vanek for technical assistance with those studies, and Dr. Antonio Campos-Neto and colleagues at The Forsyth Institute, where part of this work was carried out. The authors thank the flow cytometry core facilities at The Hospital for Sick Children, Toronto, Canada; The Forsyth Institute, Cambridge, Massachusetts, USA; and Guwahati Biotech Park, Assam, India, for technical support. The authors also express their sincere gratitude to the members of KaviKrishna Telemedicine Care, Sualkuchi, Assam, India, for their continued support and encouragement. The question addressed here originated in a 1994 conversation in Sualkuchi in which Krishna Ram Das proposed that cells subjected to severe stress might acquire a protective, altruistic state, and suggested oxygen deprivation as an experimental model. We acknowledge him, and the Jiva Upakara Tantra tradition of Kamrup within which that question was framed. We also thank the late Jagat Ghora, the late Acharya Dayal Krishna Bora, and Hem Bhai of Shanti Sadhana Ashram for sustained philosophical guidance. The institutional and intellectual history of this research programme is documented separately (20).

## AI usage disclosure

Authors acknowledges the use of generative AI tools, mainly Google Gemini Pro and Anthropic Claude Pro solely for grammar, spelling as well as language readability. All AI-suggested edits were manually verified by the authors, who assume full responsibility for the integrity of the manuscript.

